# Charge mitigation improves tomogram resolution and enables laser phase plate imaging of biological lamellae

**DOI:** 10.64898/2026.12.11.773421

**Authors:** Joshua L. Dickerson, Eric S. Cooper, Laina N. Hall, Hang Cheng, Garrett A. Greenan, Yue Yu, Pavel K. Olshin, Anchi Cheng, Jessie T. Zhang, Petar N. Petrov, Bridget Carragher, David A. Agard, Holger Müller, Bronwyn A. Lucas

## Abstract

Cryogenic electron microscopy (cryo-EM) and tomography (cryo-ET) of focused-ion-beam-milled cellular lamellae are limited to large, abundant complexes. Laser phase plates (LPPs) could improve macromolecular detection by generating contrast without defocus. However, lamellae charge under irradiation, which both causes beam-induced motion that decreases resolution and misaligns the electron beam with the laser, precluding LPP imaging. Using LPP Ronchigrams, we built a quantitative model showing that charging grows until dielectric breakdown between the illuminated area and nearest conductor. Thin carbon or aluminium coatings reduced charging more than tenfold with minimal loss in signal-to-noise ratio. Carbon coating reduced apparent and physical beam-induced motion and halved the number of particles needed for 4.4 Å resolution subtomogram averages. Carbon-coated lamellae could now be imaged with a consistent phase shift using an LPP, allowing location and classification of ribosomes. Charge mitigation thus improves *in situ* cryo-EM and cryo-ET and removes a key obstacle to LPP imaging.

## Introduction

A central aim of cryogenic electron microscopy (cryo-EM) is to identify and determine the structures of a more complete repertoire of macromolecules, ideally within their native cellular context. Radiation damage limits the electron fluence that can be used, and therefore the signal-to-noise ratio (SNR) of each particle. This sets a fundamental limit on the smallest macromolecule that can be reliably identified and aligned, restricting the proportion of the functional proteome that can be structurally characterized. ^1^ Dose-dependent phenomena such as physical motion of the specimen at the onset of irradiation ^2–4^ and charge accumulation ^5–9^ reduce the SNR further and so raise this size limit. ^10,11^ Decades of work to mitigate these effects now allow single-particle cryo-EM of purified complexes to approach the radiation-damage limit, ^12,13^ and new imaging technologies are being developed to detect still smaller macromolecules, ^14,15^ of which the laser phase plate (LPP) is particularly promising. By using a high-intensity continuous-wave laser to shift the phase of unscattered electrons, ^16–19^ the LPP generates image contrast without defocus, ^20^ improving the identification and structure determination of small proteins. ^21^ These gains could be particularly valuable in cells, where thick, crowded specimens make particles harder to identify and align than in purified samples. ^22^

Charge accumulation is a particular obstacle for imaging cells. Amorphous ice is an electrical insulator, and the electron beam ejects secondary electrons from the specimen, leaving a positive charge in the irradiated region. ^5–9^ The field from this charge acts as an electrostatic lens that shifts and converges the electron beam, ^7^ causing image shifts and distortions in conventional imaging. In single-particle cryo-EM, this charge is largely dissipated when a conductive support film is irradiated together with the ice, ^23–26^ and suppressing it improves the resolution of reconstructions. ^9^ Imaging cells requires first thinning them, usually by focused ion beam (FIB) milling, to a typical thickness of 150–250 nm. ^27,28^ The resulting lamellae are typically several micrometres wide, and milling removes any conductive support from this area, so charge builds up with no nearby path to ground.

The LPP is far more sensitive to lensing from sample charging than conventional imaging. To give its full phase shift, the unscattered electron beam must be focused onto an antinode of the laser standing wave, and even a weak lens at the specimen moves this focus out of the laser plane. We find that on uncoated lamellae, charging moves the electron focus so far from the laser plane that instead of a phase contrast image of the specimen, a Ronchigram image of laser fringes appears on the camera. Platinum coatings applied to lamellae after milling have been presented as a strategy to mitigate sample charging, ^29,30^ but platinum scatters electrons strongly, which reduces the SNR, and its effect on charging has not been quantified. An effective coating for lamellae must instead be conductive enough to dissipate charge while adding as little scattering as possible.

Here we measure charging with the LPP itself, whose Ronchigram fringes report electron beam lensing by the charged sample. We find that charging depends on the distance to the nearest conductor and is suppressed only when a conductor lies within the illuminated area. A thin film of evaporated carbon or sputtered aluminium places a conducting layer across the whole lamella, reducing charging by more than an order of magnitude for a few per cent loss of SNR. Carbon coating also reduces both the apparent and the physical charge-induced motion several-fold, and in conventional cryo-ET gives tomograms with higher local resolution and higher-resolution ribosome subtomogram averages from the same number of particles. During laser phase plate imaging of coated lamellae the beam stays close to the laser plane and antinode, giving LPP images with a consistent phase shift in which ribosomes can be located by two-dimensional template matching and distinguished by rotational state.

## Results

### Laser phase plate Ronchigrams show that carbon coating suppresses charging of lamellae

To generate the maximal phase shift during LPP imaging the electron beam is focused at the centre of a laser antinode. If the focus moves out of the laser plane, the beam spans several antinodes, each of which acts as a weak diverging lenslet. The image then becomes a Ronchigram of laser fringes rather than a phase contrast image of the specimen (Methods). During LPP imaging of uncoated yeast lamellae, dense fringes developed within each exposure (Fig. 1a; Supplementary Movie A), showing that charge on the specimen acts as an additional lens that shifts the focus away from the laser plane. The density of these fringes, *k*, is set by the strength of the lens formed by the specimen,

**Figure 1.**
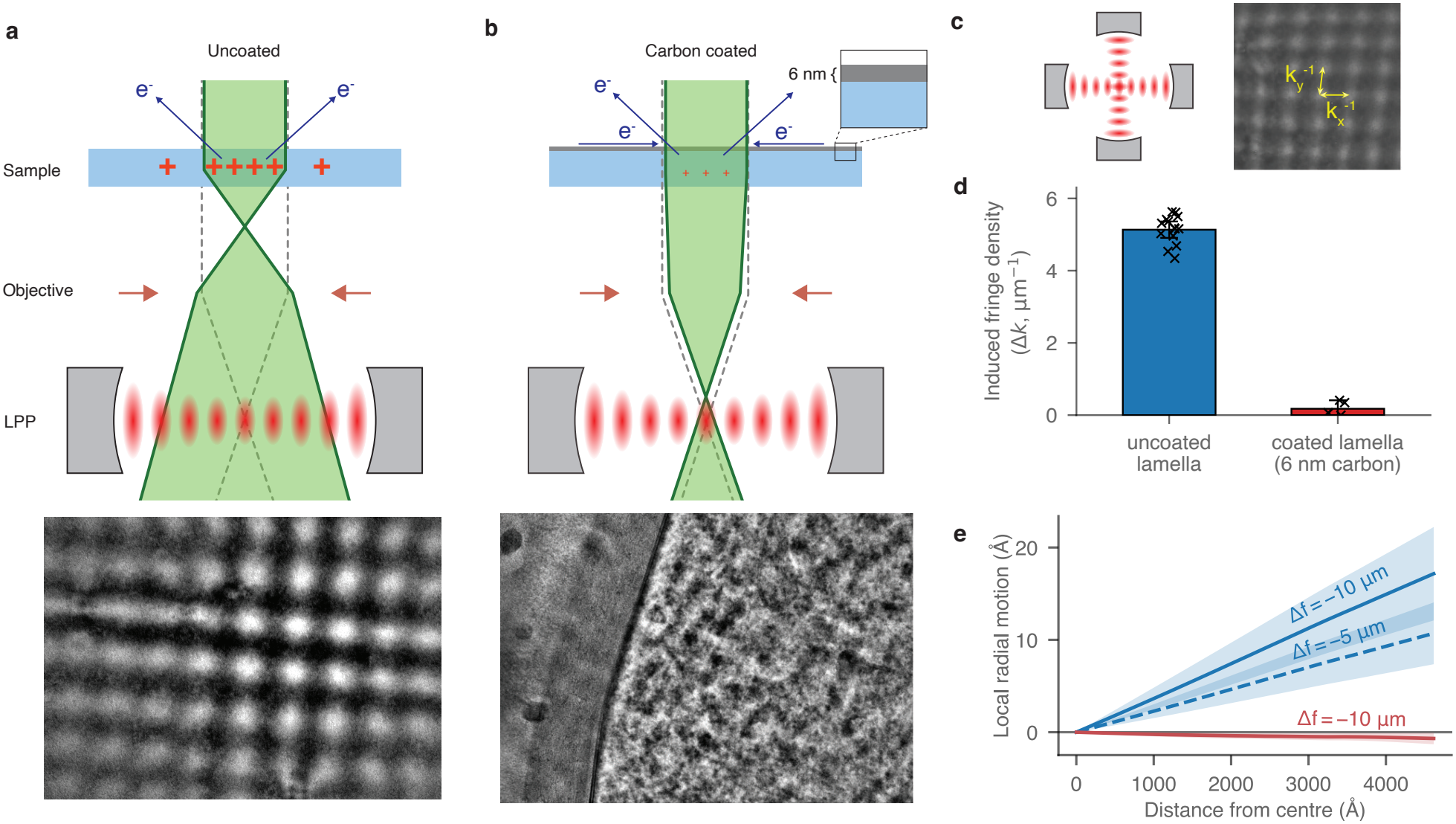
Carbon coating lamellae after milling mitigates charge accumulation. **a**, Without carbon coating, lamellae accumulate positive charge under irradiation of the electron beam. This charge focuses the electron beam above the back focal plane, causing misalignment with the laser phase plate and visible laser fringes in the image. **b**, When the lamellae are carbon coated, the sample charge is substantially reduced, allowing the electron beam to remain aligned with the laser plane. The applied 6 nm carbon coat leads to just 3.6% loss of SNR. **c**, Schematic of the crossed laser phase plate and an example Ronchigram. *k*_*y*_ and *k*_*x*_ are the fringe densities measured, and the mean of them relative to vacuum is Δ*k*. **d**, Bar chart comparing the mean lensing from charging for an uncoated lamella and a lamella with 6 nm of carbon. Charge-induced lensing is the increase in laser fringes per µm over a vacuum reference, from the mean of the final three frames of each movie. **e**, Uncoated lamellae (blue) exhibit apparent motion that grows linearly as a function of the distance from the centre of the beam. This motion is proportional to defocus, consistent with a model of the charge-induced lensing. Carbon coating (red) reduces this motion by more than an order of magnitude. **d**,**e**, Error bars and shaded regions are 95% confidence intervals across movies (**d**) and positions (**e**).

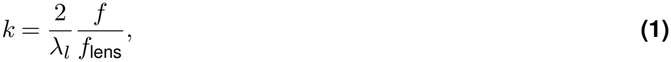

where *λ*_*l*_*/*2 = 1064 nm*/*2 is the periodicity of the laser standing wave, *f* = 6.8 mm is the effective focal length of the objective and transfer lenses, ^31^ and *f*_lens_ is the focal length of the charge-induced lens. Because *k* scales with *f*, the long effective focal length of the LPP optics amplifies the effect of a given charge-induced lens. With the crossed LPP, ^20,31^ the two standing waves produce a grid with fringe densities *k*_*x*_ and *k*_*y*_, and we use their mean, *k* = (*k*_*x*_ + *k*_*y*_)*/*2, to measure lensing (Fig. 1c). By fitting the fringe density across a 500 nm field of view, we measure *k* with a precision of 0.06 fringes per micron, about 1% of the typical lensing on a charged lamella. To measure charging, we offset the focus slightly above the laser plane (Methods) and record the increase in fringe density relative to vacuum, Δ*k*. Additionally, the position of the fringes relative to the calibrated antinode reports deflection of the beam. We express this offset along x and y in fringes, giving the magnitude and direction of deflection. One fringe corresponds to moving the focus by one antinode spacing, *λ*_*l*_*/*2 = 532 nm, in the laser plane.

If lamellae charge because they lack a path to ground, a conductive film that provides one should prevent it. Indeed, we found that 6 nm of amorphous carbon applied by electron-beam evaporation after FIB milling was sufficient to substantially reduce charging (Fig. 1b). On uncoated lamellae, the fringe density increased by about 5 µm^−1^ relative to vacuum during an exposure, whereas with the carbon coating it increased by only about 0.2 µm^−1^ (Fig. 1d; Supplementary Movies A and B). At 5 µm^−1^, the azimuthally averaged phase shift falls to half its maximum within 80 nm of the beam centre, whereas at 0.2 µm^−1^ it stays within 1% of its maximum across the field of view (Supplementary Fig. 1a). The coating therefore reduced charge-induced lensing by more than an order of magnitude, for a predicted SNR loss of less than 4%. We also measured charging with an established assay on a conventional TEM, in which positive charge shrinks the central spot of an underfocused diffraction pattern. ^5^ Lamellae accumulated positive charge whether milled with gallium or argon ions, whereas holey-grid specimens do not charge when the support foil is irradiated together with the ice (Extended Data Fig. 1a–d; Methods).

While the LPP is particularly sensitive to charging, charge-induced lensing also causes apparent beam-induced motion in conventional images, because a lens at the specimen changes the magnification of a defocused image (Methods). We found that carbon coating reduced this motion by more than an order of magnitude (Fig. 1e), and therefore we expect charge mitigation to also benefit conventional cryo-ET.

### A breakdown-limited model explains how charging depends on the distance to a conductor

The sensitivity of the Ronchigram-based assay allowed us to investigate in more detail what causes sample charging and what limits it (Fig. 2a,b). Irradiation ejects secondary electrons, and the positive charge left behind builds up until the electric field reaches the breakdown field of ice, *E*_*c*_, which ranges from 0.3–0.6 MV/cm in bulk ice to 20 MV/cm in vapour-deposited films 60–120 monolayers thick. ^9,32,33^ We therefore modelled the surface potential as a flat-topped cone, flat within the illuminated area, where the beam makes the ice conducting, ^5^ and falling with slope *E*_*c*_ to zero at the nearest conductor (Fig. 2a; Extended Data Fig. 2). Near the beam centre, this potential acts as a thin lens of strength

**Figure 2.**
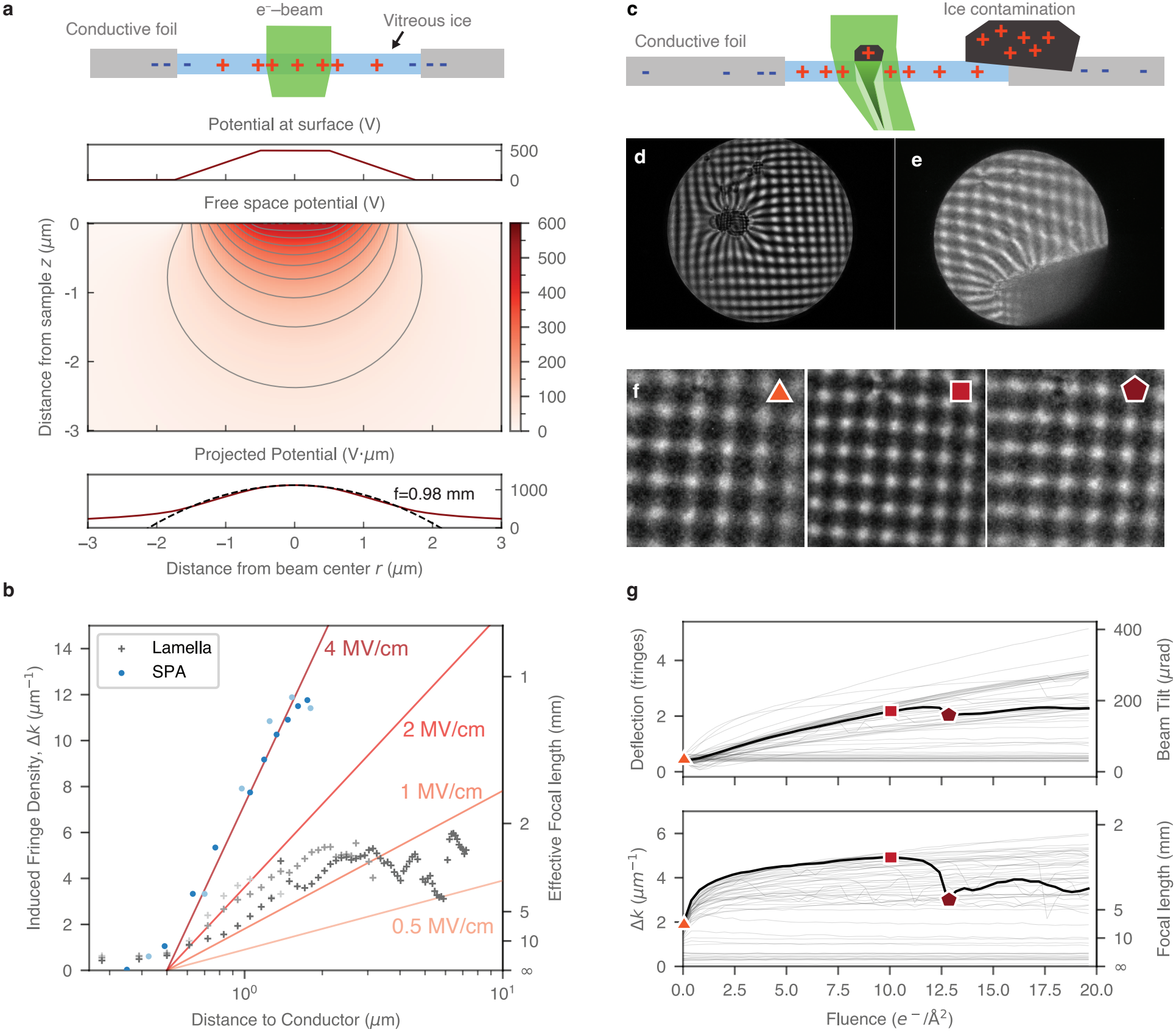
A breakdown-limited model explains how lamella charging depends on distance to a conductor. **a**, Model of charging due to scattering of secondary electrons. The sample potential *V* (*r, z* = 0) models the steady state for a breakdown field *E* = 4 MV*/*cm. The free space potential *V* (*r, z*) is a solution to Laplace’s equation above and below the sample with *V →* 0 as *r, z → ∞* The projected potential Φ(*r*) = ∫*dzV* (*r, z*) is approximated by the quadratic phase profile of a lens with *f* = 0.98 mm. **b**, Lensing for samples illuminated with *d* = 1 µm beams is plotted as function of distance to conductor for lamella (grey crosses) and single particle samples (blue circles). Different shades represent sample locations. Lines show modelled lensing for *E* = {0.5, 1, 2, 4} MV/cm. **c**, Schematic and images showing the effect of ice crystals on observed lensing. Ice crystals within the field of view cause strong lensing while ice crystals outside of the field of view primarily cause deflection. **d**, Ice crystal illuminated by the electron beam, leading to strong local lensing. **e**, Ice crystal on top of a lamella. **f**, Example frames from the dynamics of a single site show charging and spontaneous discharging. **g**, Temporal dynamics of charging on lamella. Net deflection in fringes (top) and lensing (bottom) evolve as a function of incident fluence.

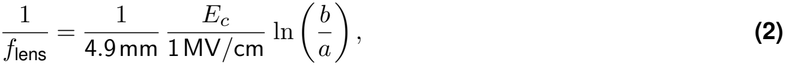

where *a* is the beam radius and *b* is the distance from the beam centre to the nearest conductor (Methods). Lens strength therefore scales with *E*_*c*_ but only with the logarithm of the distance to the nearest conductor, measured in beam radii.

We tested the model by moving a 1 µm beam across a 3.5 µm hole in a BSA-containing holey grid, which varies the distance to the conductive foil (Fig. 2b; Extended Data Fig. 2). Lensing followed the predicted logarithmic dependence, consistent with a breakdown field of 4 MV/cm. Lamellae, measured at the positions marked in Extended Data Fig. 3, also followed an approximately logarithmic dependence, consistent with *E*_*c*_ = 1 MV*/*cm, with deviations of up to 50% that partly reflect charging and discharging dynamics (Extended Data Fig. 1e). Charging of lamellae is therefore limited by dielectric breakdown, and its strength is set by the breakdown field of the ice and by the distance to the nearest conductor, which on a lamella lies micrometres from the beam.

### Ice contamination and discharging events make lamella charging heterogeneous

Our Ronchigram-based assay also revealed charging that the model does not capture. Ice crystals and other strong phase objects distorted and deflected the beam locally (Fig. 2c). A single small ice crystal in the field of view acted as a lens with a focal length of less than 300 µm (Fig. 2d), and ice crystals deflected the beam towards themselves, distorting nearby fringes (Fig. 2e). Following lensing and deflection through an exposure revealed complex dynamics (Fig. 2f,g). Deflection reached up to 0.4 mrad, typically towards an ice chunk outside the field of view (Extended Data Fig. 3). Lensing often rose to a maximum and then dropped abruptly as the lamella discharged, and a small ice crystal that was visible at maximum charging discharged at the same moment (Fig. 2f,g). Charging of real lamellae therefore depends not only on the distance to the nearest conductor but also on local contamination and abrupt discharges.

### A conductor within the illuminated area suppresses charging with little SNR cost

The model of dielectric breakdown predicts that a conductor prevents charging only if it lies within the illuminated area, as the support foil does in single-particle specimens (Extended Data Fig. 1c). On a lamella, this means placing a conductor in the beam path, for example as a thin film across the whole lamella (Fig. 3a), so the coating must also scatter as few electrons as possible. We estimated the resulting SNR loss from the elastic and inelastic mean free paths of three candidate materials: platinum, aluminium and carbon (Methods). Platinum, which has previously been used to coat lamellae, ^29,30^ scatters strongly, and just 2.5 nm is predicted to reduce SNR by 20%, equivalent to about 77 nm of additional ice. Carbon and aluminium scatter much more weakly, and 6 nm of each is predicted to reduce SNR by only 3.6% and 6%, equivalent to about 13 and 23 nm of ice, respectively (Fig. 3b).

**Figure 3.**
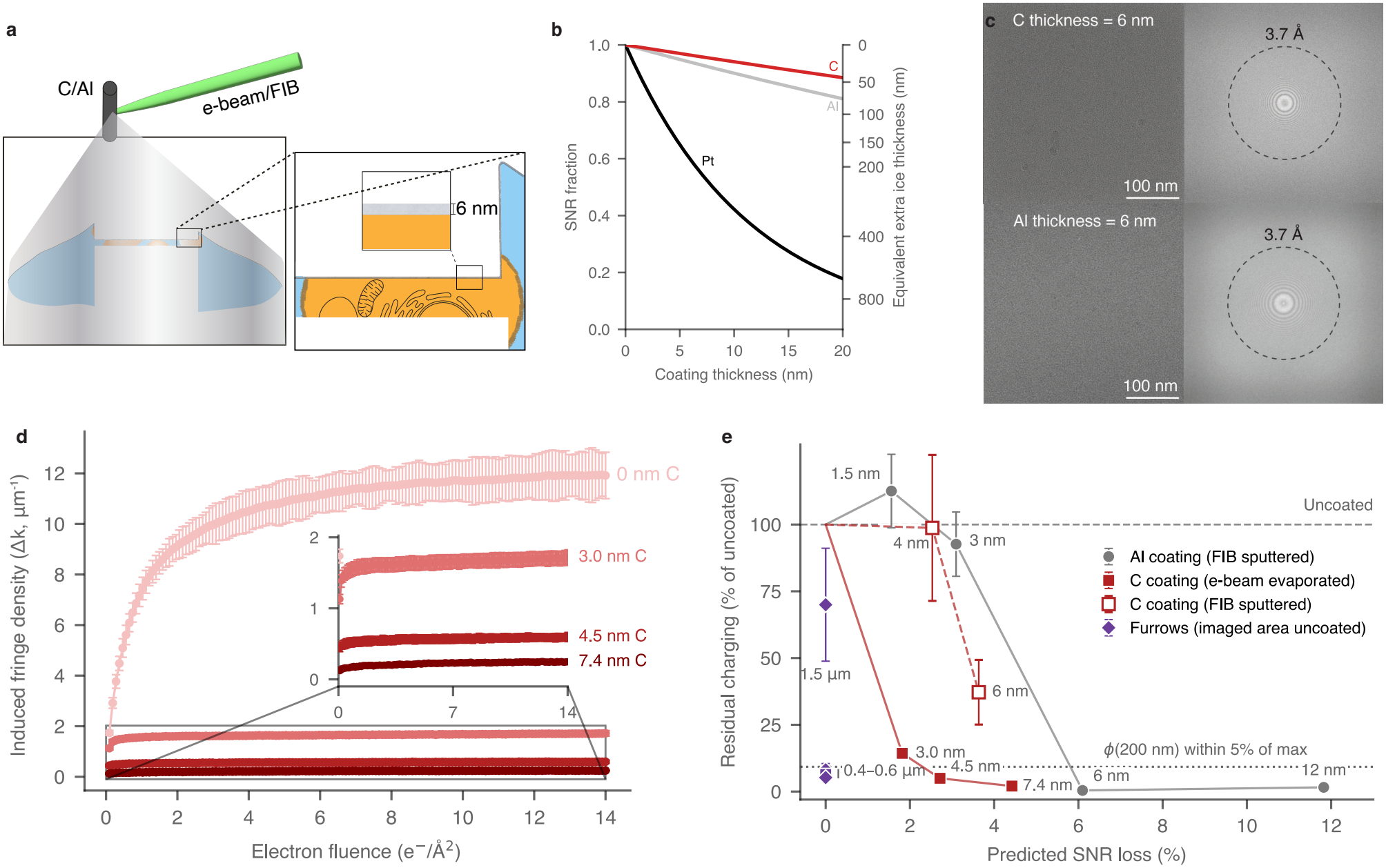
Thin light-element coatings suppress charge accumulation at a small cost in SNR. **a**, After FIB milling cellular lamellae, the grid is coated on one side with *≈*6 nm of carbon by electron beam evaporation or 6 nm of aluminium by sputtering in the FIB chamber. **b**, Predicted SNR loss as a function of coating thickness for carbon, aluminium and platinum, calculated from elastic and inelastic mean free paths (Methods). The right-hand axis gives the additional thickness of amorphous ice that would cause the same SNR loss. A 6 nm carbon film is predicted to reduce SNR by *≈*3.6%, equivalent to *≈*13 nm of additional ice, whereas 2.5 nm of platinum reduces SNR by *≈*20%. **c**, Micrographs (left) and Fourier transforms (right) of BSA specimens coated with 6 nm of carbon (top) or aluminium (bottom). Dashed circles mark 3.7 Å; the absence of an ice ring indicates that coating did not devitrify the specimen. **d**, Change in Ronchigram fringe density relative to vacuum as a function of electron fluence for BSA specimens on R3.5/1 holey grids coated with 0, 3.0, 4.5 or 7.4 nm of electron-beam-evaporated carbon. The inset shows the coated specimens on an expanded scale. A 3 nm film reduced charge accumulation *≈*7-fold, and 7.4 nm left only *≈*0.2 µm^−1^ of residual charging. Points are means of six movies per coated thickness and three for the uncoated specimen, and error bars are 95% confidence intervals. **e**, Residual charge accumulation plotted against predicted SNR loss (calculated as in **b**) for all conditions tested: electron-beam-evaporated carbon, FIB-sputtered carbon and aluminium, and conductive ridges produced by furrow milling. Residual charging is the vacuum-subtracted change in fringe density averaged over 10–14 e^−^/Å^2^, expressed as a percentage of an uncoated specimen measured in the same session (dashed line). Ridges are plotted with the distance from the imaged region to the ridge. Ridge measurements were made on lamellae; all other conditions on BSA holey grids. The dotted line marks the residual charging below which the phase shift 200 nm from the beam centre stays within 5% of its maximum (Supplementary Fig. 1a). Error bars are 95% confidence intervals.

We therefore tested carbon and aluminium, the most practical of the light conductive elements (Methods), and compared them with platinum. We tested carbon evaporated with an electron beam, and all three materials deposited by sputtering with the FIB inside the vacuum chamber. As an alternative that adds no material to the imaged area, we also tested conductive ridges left by furrow milling ^34^. Films of 6 nm evaporated carbon or sputtered aluminium added little visible background and did not devitrify the specimen (Fig. 3c).

To find the thinnest carbon film that allows stable LPP imaging, we measured charging on BSA specimens on holey grids (Methods) coated with 3.0 to 7.4 nm of electron-beam-evaporated carbon (Fig. 3d). Because a coated surface is governed by conduction through the film rather than breakdown of the ice, this threshold should largely transfer to lamellae of any thickness. We set the threshold for stable imaging at a residual fringe density of 0.51 µm^−1^, which holds the phase shift across a 400 nm field of view within 5% of its maximum (Supplementary Fig. 1a). Evaporated carbon films of 4.5 nm or more met this threshold, at a predicted SNR cost of 2.7%, and charging fell further as the film thickened (Fig. 3d,e). Deposition rate also mattered, because a 6 nm film evaporated at 0.2 Å/s, rather than the usual 1–4 Å/s, did not suppress charging in the defocused-diffraction assay (Extended Data Fig. 4).

Electron-beam evaporation requires an instrument outside the FIB-SEM and a vacuum transfer to reach it, making it inaccessible to many users and introducing the potential for signal-reducing ice contamination. Sputtering with a plasma FIB using targets mounted on the sputter needle avoids this by coating within the same chamber (Extended Data Fig. 5a; Methods). Sputtered platinum suppressed charging but added a clearly visible background (Extended Data Fig. 5b). Sputtered carbon was non-uniform and far less effective than evaporated carbon, leaving more than a third of the uncoated charging at 6 nm (Fig. 3e; Extended Data Fig. 5c). Aluminium films of 3 nm or less did not reduce charging, but films of 6 nm or more reduced charging to below our detection limit, at a predicted SNR cost of 6% (Fig. 3b,e; Extended Data Fig. 5d). Aluminium also sputtered about 30 times faster than carbon and formed approximately uniform films (5.3–7.8 nm, Extended Data Fig. 5e,f).

Conductive ridges are a potentially attractive alternative to continuous films because they place a conductor within the illuminated area but outside the field of view and require no additional hardware. Furrow milling ^34^ leaves ridges beside the imaged area coated with platinum, which we expected to dissipate charge. To test this, we prepared lamellae following their procedure (Extended Data Fig. 6a–c). When the beam overlapped a ridge, charging was less than a tenth of that on a control lamella, but when the beam stopped short of a ridge most of the charging remained (Fig. 3e, Extended Data Fig. 6d). Furrow milling therefore suppresses charging only when the imaged area lies within about one beam radius of a ridge.

Only evaporated carbon of 4.5 nm or more, aluminium of 6 nm or more and imaging beside a ridge met our threshold for stable LPP imaging (Fig. 3e). Of these conditions, we chose evaporated carbon for the experiments that follow since it combined the lowest SNR cost with access to the whole lamella.

### Carbon coating reduces charge-induced motion in cryo-ET

Charging also causes beam-induced motion (Fig. 1e), which limits resolution in conventional cryo-ET, so we next asked how charging distorts the image and whether suppressing it improves tomograms. Because a charged specimen acts as a lens, our model predicts that defocused features should appear to move radially, by an amount proportional to both defocus and distance from the beam centre, and in opposite directions in underfocus and overfocus (Supplementary Fig. 1b; Methods). We refer to this apparent motion as optical motion. Physical motion of the specimen, in contrast, is independent of defocus, so a defocus series, recording the same position at several defoci, separates the two. We recorded a defocus series at −10, −5, +5 and +10 µm at 10 positions on one uncoated yeast lamella and 6 positions on one carbon-coated lamella, after a pre-exposure of 10 e^−^/Å^2^ to relax mechanical stress, and discharged the lamella between exposures (Methods).

As predicted, local motion on the uncoated lamella pointed away from the image centre in underfocus and towards it in overfocus, grew with distance from the centre (Fig. 4a,b) and varied linearly with defocus (Fig. 4c). The slope of 0.53 Å per micrometre of defocus at 200 nm on the uncoated lamella corresponds to a lens with a focal length of 3.8 mm, within the range we measured on uncoated lamellae with the LPP (Fig. 2b,g). This suggests that the same charge-induced lens produces both the laser fringes in LPP images and the defocus-dependent motion in conventional images. We observed little dependence on defocus for the carbon-coated lamella, showing that the coating removed the majority of this optical motion. Global motion also depended on defocus only on the uncoated lamella (Extended Data Fig. 7a,b), suggesting asymmetric charging around strong features such as ice contamination.

**Figure 4.**
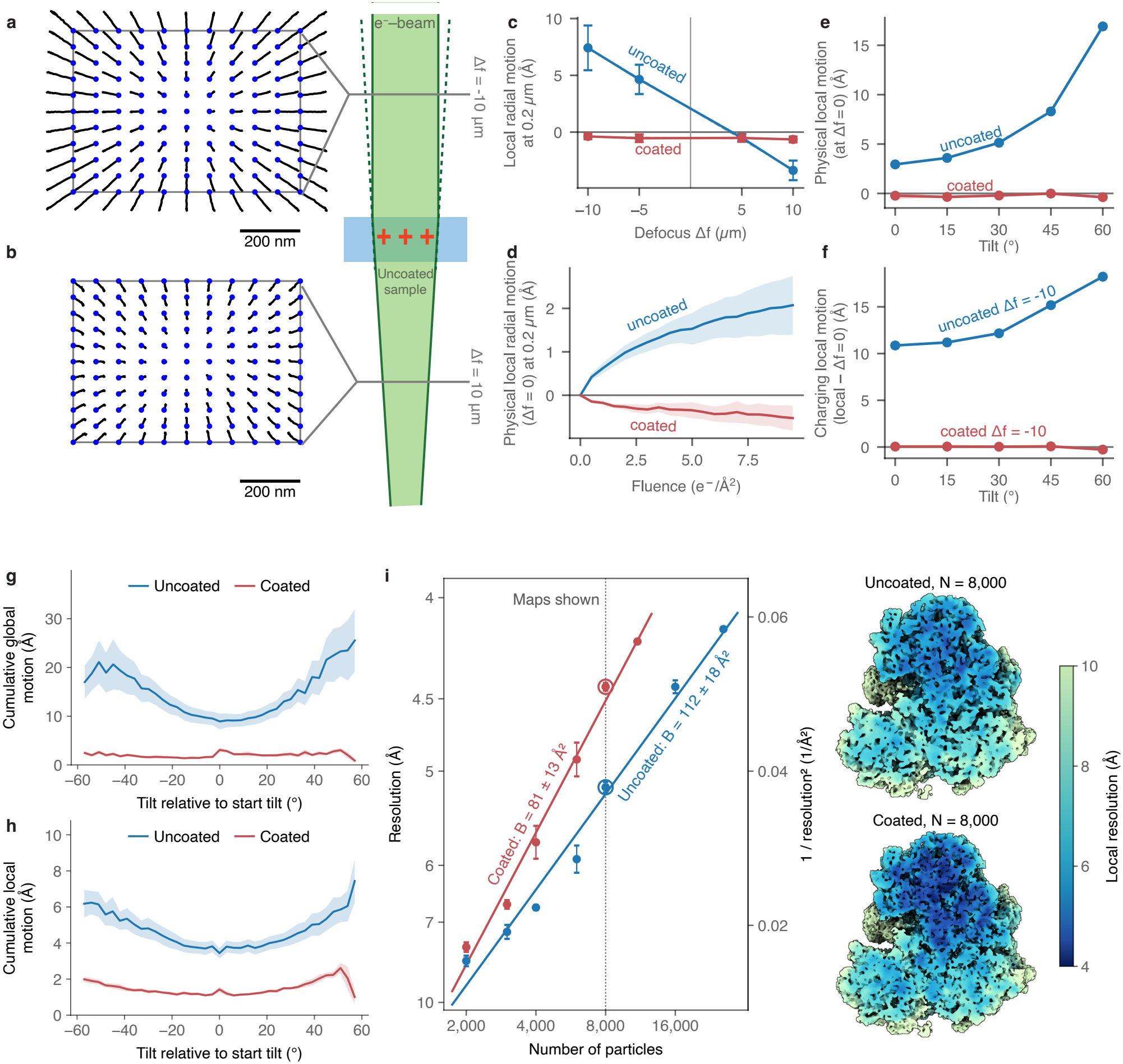
Carbon coating lamellae reduces motion during cryo-ET data collection. **a**,**b**, The mean local motion trajectories for data collected on uncoated lamella at −10 µm defocus (**a**) and +10 µm defocus (**b**). Trajectories are amplified 60×. The direction of motion is inverted when the sign of defocus is flipped, consistent with local motion caused by charging. **c**, Plot showing the local radial motion 0.2 µm from the image centre, as a function of defocus for uncoated and carbon coated lamellae. Points are means over positions, and dashed lines are least-squares fits. Positive represents radial motion away from the image centre and negative towards it. The motion being non-zero when in-focus suggests charge accumulation is causing physical motion of the specimen. **d**, Plot showing the fitted local motion at a defocus of 0 and a distance of 0.2 µm from the image centre. Error bars are 95% confidence intervals of the fitted intercept. **e**, Plot showing the mean physical component of the charge-induced motion as a function of specimen tilt. Increased physical motion suggests charge is inducing buckling of the sample. **f**, Plot showing the optical component of the charge induced motion as a function of specimen tilt. The optical effect of charging is also increasing with specimen tilt. **g**,**h**, Plots showing the cumulative global motion (**g**) and local motion (**h**) as a function of tilt angle for a tomography data collection. All error bars are 95% confidence intervals across tilt series. **i**, Rosenthal–Henderson *B*-factor plot for 80S ribosome reconstructions collected from uncoated (blue) and carbon-coated (red) lamellae. The error bars are 95% confidence intervals from 5 repeats, and the *B*-factor uncertainty the 95% confidence interval from the linear fit of 1/resolution^2^ vs the logarithm of the particle number. The local resolution of the reconstructions from 8,000 particles (marked in circles) shows the improved resolution for the coated sample.

However, optical motion was insufficient to explain all of the observed, charge-induced motion. The linear fits of defocus vs local radial motion did not pass through the origin, revealing physical motion of the specimen (Fig. 4c). Uncoated lamellae moved outwards, whereas coated lamellae moved much less and slightly inwards (Fig. 4d). This physical motion was dependent on charging, since it did not decline with prior fluence, ruling out continued stress relaxation (Extended Data Fig. 7c), and was smaller when the lamella was not discharged before the exposure (Extended Data Fig. 7d).

To test whether the physical motion was in the plane of the lamella or out of it, we separated the two components with measurement pairs at ±10 µm defocus over a range of tilts on an uncoated and carbon-coated lamella. The physical component increased with tilt and was directed perpendicular to the tilt axis, out of the plane of the lamella, as expected for buckling (Fig. 4e; Extended Data Fig. 7e). Because this motion is out of plane, high-tilt images in a tilt series will have the largest motion. On the uncoated lamella it pointed the same way at every position, consistent with a lamella that already curved away from the grid buckling further as it expanded under irradiation. The carbon-coated lamella moved the opposite way, as expected if there was flattening. Coating the convex side of pre-buckled single-particle specimens, in which the ice buckles away from the grid on freezing, ^4^ likewise reversed the motion (Supplementary Note 1; Supplementary Fig. 2). The optical component also grew with tilt, although it stayed smaller than the physical component (Fig. 4f). On a carbon-coated lamella, LPP fringe density rose by 0.8 fringes per micron as the lamella was tilted by 50° (Extended Data Fig. 7f). This suggests that the strength of the specimen lens increases with tilt, which will need to be accounted for during LPP tomography.

Our model predicts that charging from a single exposure extends beyond the imaged area and across an entire lamella. Indeed, on an uncoated lamella, positions one to three beam diameters from a first exposure moved less if exposed immediately after the reference position rather than discharged between exposures (Extended Data Fig. 7g,h). When the first position was imaged again, its motion partly recovered towards its level after a discharge (Extended Data Fig. 7i), likely because secondary electrons from the second exposure neutralized some of its charge. ^7^ In parallel or montage cryo-ET, where several positions on a lamella are imaged in turn, each position will therefore discharge and recharge repeatedly, so charge-induced motion persists throughout the tilt series.

Both optical and physical charge-induced motion could therefore limit resolution in cryo-ET. To measure the effect of arresting charging on tomogram quality, we used the parallel data collection strategy PACEtomo ^35^ to collect 53 tilt series on six uncoated and 29 on four evaporated carbon-coated yeast lamellae, with similar lamella thickness and defocus (Extended Data Fig. 8a,b; Methods). Coating reduced cumulative global motion about sevenfold and local motion threefold (Fig. 4g,h). On uncoated lamellae global motion more than doubled from low to high tilt, whereas on coated lamellae it stayed at about 2 Å. Tomograms of coated lamellae had a higher median local resolution, 47.4 versus 50.2 Å, and tilt images whose CTF could be fitted to higher resolution (Extended Data Fig. 8c–e; Methods). The higher resolution tomograms resulted in higher resolution 80S ribosome subtomogram averages. With 8,000 particles the coated average reached 4.44 Å compared with 5.08 Å for uncoated lamellae, and its lower Rosenthal–Henderson *B*-factor, ^36^ 81 ± 13 versus 112 ± 18 Å^2^, meant that uncoated lamellae needed about twice as many particles to reach 4.4 Å (Fig. 4i; Extended Data Fig. 8f). By suppressing charge-induced motion, carbon coating therefore improves both the resolution of tomograms and the resulting subtomogram averages, as Khavnekar *et al*. also observed for platinum coating. ^30^

### Mitigating charging enables high-resolution LPP-imaging of biological lamellae with a consistent phase shift

A primary goal of the study was to collect cryo-EM data on lamellae using the LPP, which charging precludes (Fig. 1a). Evaporated carbon coating reduced lensing on a lamella to about 0.2 µm^−1^ (Fig. 1d). We did not yet know whether this would be sufficient to hold the phase shift close to its maximum throughout data collection, or whether the images would retain enough signal to locate and classify particles. We therefore recorded micrographs of two carbon-coated yeast lamellae at a nominal maximum phase shift of 75° and within about 0.5 µm of focus, each paired with a second image 1.5 µm further underfocus for defocus estimation (Methods). In these micrographs, membrane features and densities representing cellular structures were clearly evident (Fig. 5a).

**Figure 5.**
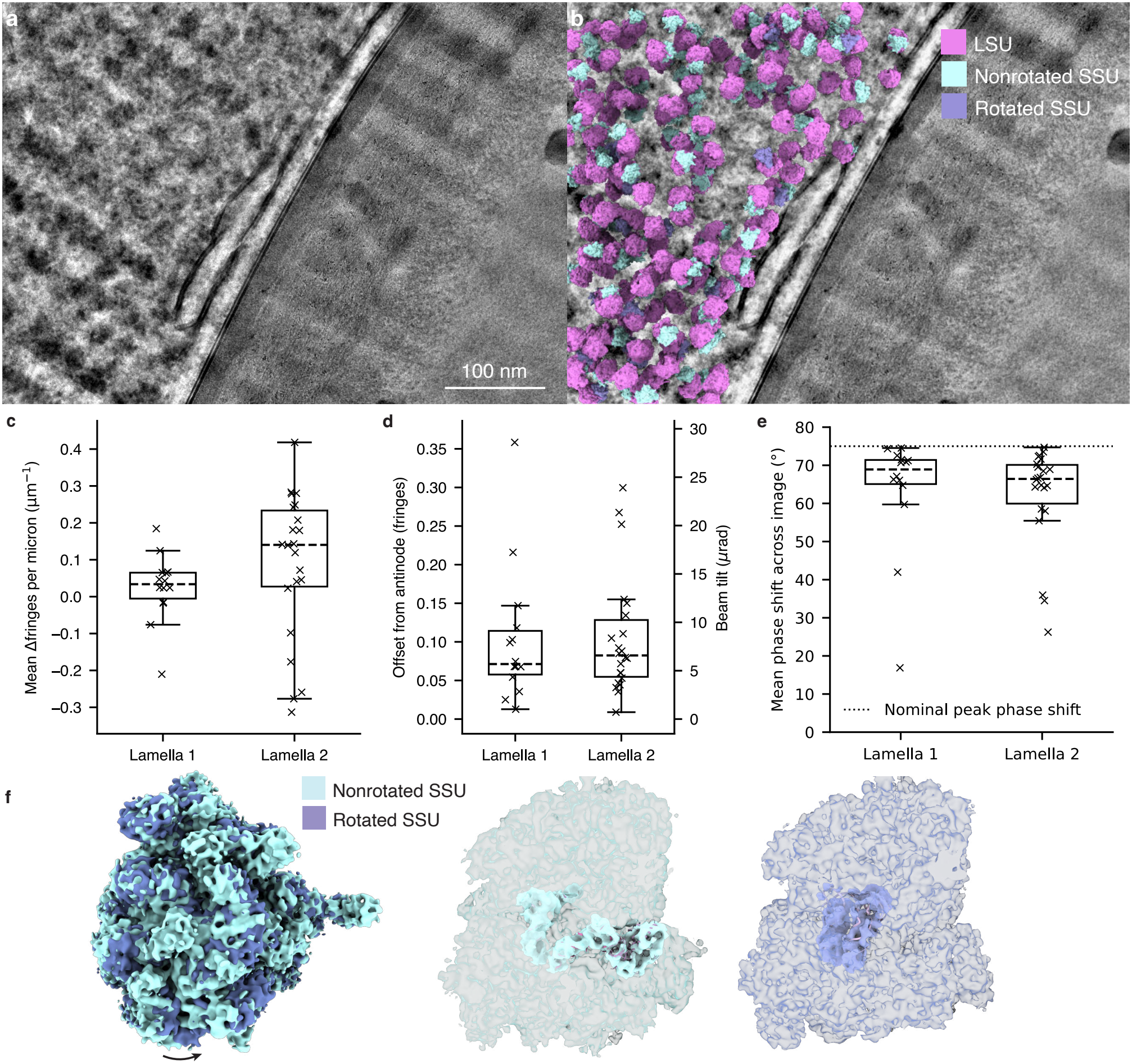
Mitigating charging enables high-resolution LPP imaging of biological lamellae with a constant phase shift. **a**, An example micrograph showing a yeast cell wall. We were able to identify ribosomal subunits in the cytoplasm using 2D template matching (2DTM) (**b**). **c–e**, Box plots characterising the laser alignment in each image across two lamellae. **c**, shows the spread in fringes per micron to determine how stable the back focal plane was with respect to the laser. **d**, shows the offset of the beam focus from the nearest antinode, in fringes. **e**, shows the estimated mean phase shift across the image. Boxes show the median and interquartile range (IQR), whiskers extend to the furthest point within 1.5× the IQR, and points are individual micrographs. **f**, Reconstructions of 80S ribosomes after being classified as having a rotated (*≥*4°) or nonrotated (<4°) small subunit (SSU). Features within 5 Å of tRNAs or eEF1A are highlighted.

Large ribosomal subunits (LSUs) were identified in these micrographs by two-dimensional template matching (2DTM) with Leopard-EM ^37^ (Fig. 5b), with scores comparable to those for yeast LSUs in conventional images ^38^ (Extended Data Fig. 9a). This was despite greater-than-expected motion early in the exposures, likely caused by cracks introduced during milling (Extended Data Fig. 9b–d).

A Ronchigram recorded after each pair of images showed the stability of the phase shift. On the first lamella, the fringe density in most images stayed within 0.1 µm^−1^ of the calibrated on-plane value, whereas on the second, which carried many small ice crystals, it was offset by a median of 0.15 µm^−1^ and varied about three times as much (Fig. 5c; Extended Data Fig. 9d). The beam stayed within 0.08 fringes of the antinode maximum, corresponding to about 90% of the maximum phase shift, in 18 of 36 images (Fig. 5d). Phase-shift maps simulated from the fringe density and beam position (Extended Data Fig. 9e,f) gave a mean phase shift within 10° of the nominal 75° in 22 of 36 images (Fig. 5e), in agreement with independent estimates from a phase-shift search in 2DTM (Extended Data Fig. 9g).

To test whether the images carried enough signal to characterise structural heterogeneity, we attempted to separate ribosomes by conformational state. Using the LSU positions and orientations from 2DTM, a constrained search for the body of the small ribosomal subunit (SSU) ^37^ classified ribosomes as rotated (SSU rotation ≥4°) or nonrotated (< 4°; Extended Data Fig. 10a). Reconstructions of the two classes resolved the distinct SSU rotation states (Fig. 5f) and reached 9.1 Å (nonrotated) and 11.2 Å (rotated), even though the SSU was not included in the template used for angular assignment (Extended Data Fig. 10b). They also showed the expected tRNA occupancy, with a tRNA in the A/T site together with eEF1A and a tRNA in the P/P state in the nonrotated class, and tRNAs in the A/A and P/P sites in the rotated class, consistent with previously described states. ^39^ LPP micrographs of carbon-coated lamellae therefore contain enough signal to identify particles, determine their orientations and recover biologically meaningful conformational states. By eliminating charging, we make it possible to image cellular lamellae with laser phase plate cryo-EM.

## Discussion

Biological lamellae charge when imaged, this causes motion which degrades image quality. During laser phase plate (LPP) imaging, charging moves the beam so far from the laser plane and antinode that imaging uncoated lamellae is infeasible. This electron beam lensing also inherently causes artifacts in other imaging modalities that are sensitive to low spatial frequency information, including imaging at large defocus (Fig. 4a–c,f) or with a Volta phase plate. ^29^ A thin conductive coating of carbon or aluminium, applied after milling, reduces charge accumulation by more than an order of magnitude. Carbon films of 4.5–6 nm are predicted to cost 2.7–3.6% of SNR, which is small compared with the roughly 1.4× gain in SNR from the LPP. ^20^ For most applications we recommend 6 nm of carbon evaporated at more than 1 Å/s. Although 4.5 nm was enough on single-particle specimens, lamellae are rougher, which could make thin films less continuous and less well connected to ground, so lamellae may need slightly thicker coatings. Where lamellae cannot be transferred to an evaporator under vacuum, 6 nm of aluminium sputtered in the FIB chamber suppresses charging at about twice the SNR cost of carbon. Conductive ridges produced by furrow milling ^34^ add no scattering but suppress charging only within about a beam radius of a ridge. Tilt series tracking therefore needs to be precise enough to keep the beam on a ridge at every tilt, or have furrows so narrow that little of the lamella remains for imaging.

The LPP Ronchigram, which reports both the lensing and the deflection caused by charge, made it possible to compare coatings quantitatively and to detect the strong local fields around ice contamination. The breakdown-limited model explains these measurements and predicts behaviour beyond them. Because lens strength depends only on the logarithm of the distance from the beam to the nearest conductor, measured in beam radii, moving the beam closer to the edge of a lamella or changing its size has only a weak effect, and charging is suppressed only when a conductor lies within the illuminated area. Any conductor the beam overlaps should therefore work, including partial or patterned coatings, as the ridges produced by furrow milling show. The same lens strength sets the apparent motion at a given defocus, so a Ronchigram also predicts the optical component of charge-induced motion.

Several aspects of charging remain unexplained, including breakdown fields well above the bulk value for ice, the higher breakdown field on single-particle specimens than on lamellae, and the triggers of the abrupt discharging events seen on some lamellae. The model also treats the conductor as ideal, so it does not explain the residual charging on coated specimens, which decreased as carbon films became thicker. A resistive film, through which charge must flow laterally to reach ground, could explain this trend, and a beam-induced surface potential on the carbon, like the Volta potential, ^40^ could also contribute. Two observations support a resistive film. Evaporated carbon surfaces can be insulating, ^26^ and 6 nm of aluminium, a metal more conductive than amorphous carbon, reduced charging below our detection limit, whereas thicker carbon films did not. Deposition rate also affected conductivity, as carbon deposited slowly, by evaporation at 0.2 Å/s or by FIB sputtering, conducted poorly, possibly because slow growth onto a cryogenic specimen produces a less connected film and incorporates more residual water vapour. Conductive ridges suppressed charging only when the beam overlapped them substantially, possibly because milling removed platinum near their edges. Finally, most of our measurements were made on lamellae of plunge-frozen yeast, and charging and motion may differ in other cell types and in high-pressure-frozen specimens, which we did not test.

Beyond the LPP, charging is a substantial and avoidable source of the beam-induced motion that limits cryo-EM of lamellae. ^41,42^ In cryo-ET, the reduction in motion from a carbon coating outweighed its SNR cost, giving tomograms with higher local resolution and subtomogram averages that reached a given resolution with about half as many particles. We expected charging to act mainly as a lens, but defocus series showed that much of the charge-induced motion was physical buckling of the lamella. This buckling was away from the grid at every position, consistent with a lamella that was already bowed in that direction and bent further as it expanded under irradiation. Carbon on the convex face reversed this motion, as it did on single-particle specimens (Supplementary Note 1). Because a defocus series needs only a few exposures, it could be used routinely to determine whether motion in a specimen is driven by charging, and to compare supports and milling geometries designed to reduce physical motion without the confounding effect of charge-induced optical motion. ^43–46^

Charge mitigation has made LPP imaging of biological lamellae possible. Further work is required to effectively leverage the benefits of LPP imaging for *in situ* structural biology. Where the FIB-SEM and evaporator lack compatible vacuum-transfer hardware, a glove box allows lamellae to be milled and coated on separate instruments while limiting ice contamination, ^47^ which is a particular concern for the LPP because crystalline ice charges strongly. Even on coated lamellae, the beam was not always exactly in the laser plane and centred on an antinode, so the phase shift fell below its maximum across parts of some images. A Ronchigram recorded before each exposure would correct this at almost no cost. With less than 0.1 e^−^/Å^2^, it measures where the beam lies relative to the laser, so the beam can be realigned to the maximum phase shift before every image, including after beam-image shift. This correction will have the greatest impact on tomography. Because the optical effect of charging grows with tilt even on coated lamellae, LPP tilt series will need a pre-exposure Ronchigram at each position and tilt, which could be built into automated schemes such as PACEtomo. ^35^

Existing tools were sufficient to process LPP data, but both data collection and processing could be improved. To estimate the defocus of each near-focus image, we recorded a second image 1.5 µm further underfocus, whose Thon rings are easier to fit. Because the laser stayed on, defocus and phase shift were fitted together in this second image, which can converge on local minima. Tilting the beam off the laser for the second image would leave only defocus to fit, and a pre-exposure Ronchigram would confirm that the phase shift of the near-focus image is at its maximum, so that it can be fixed. Defocus also varied by about ± 0.5 µm, and reliable targeting and estimation would allow images to be recorded in focus. In-focus LPP images should improve 2DTM and enable detection of smaller complexes in cells, especially in thinner lamellae. ^21,38^ By removing charging, a few nanometres of carbon open the way for laser phase plates to bring in-focus, high-contrast imaging to *in situ* structural biology.

## Methods

### Preparation of BSA grids

For the preparation of single particle test specimens for charging measurements grids were glow discharged for 25 s with 15 mA of current using an easyGlow (Pelco) and 2 µL of 20 mg/mL bovine serum albumin (Roche) was spotted on Quantifoil® R3.5/1, Copper 300 Mesh grids, blotted for 6 to 10 s at 10 °C, 95% humidity and plunge frozen in liquid ethane using the EM GP2 cryo-plunger (Leica).

### Yeast culture and plunge freezing

W303 haploid (NucLoc) or BY4741 strains of *Saccharomyces cerevisiae* were grown in YPD to mid-log phase (OD600 0.3–0.8) at 30 °C, 200 RPM. Yeast were diluted to an OD of 0.15 and 5 µL was applied to Quantifoil R 2/2 SiO2 200 mesh Cu grids for the defocused diffraction experiments (Extended Data Fig. 1) or to UltrAuFoil R 2/2 200 mesh Au grids for all other experiments. The grids were glow discharged using an easyGlow (Pelco) for 25 s with 15 mA of current. Grids were rested for 15 s and then back-side blotted for 8 s at 27 °C and 95% humidity before being plunge-frozen into liquid ethane. The EM GP2 cryo-plunger was used for freezing yeast (Leica).

### FIB milling of yeast lamellae

For the defocused diffraction experiments (Extended Data Fig. 1d), lamellae were milled with argon or gallium ions at 30 kV using Hydra and Aquilos cryo-FIB-SEM instruments (Thermo Fisher), respectively. Quantifoil R 2/2 SiO2 200 mesh Cu grids were used. Briefly, grids were sputter coated, GIS coated for 30–60 s and sputter coated again. In the Hydra sputter coating was performed by sputtering with the argon ion beam at a voltage of 12 kV and 150 nA for 180 s. In the Aquilos sputter coating was performed for 15 s at 0.10 Torr and 30 mA. Ideal lamellae sites were identified and prepared using AutoTEM (Thermo Fisher) and stress relief cuts were milled, followed by rough milling to ~ 1 µm. Medium milling was performed using a cleaning cross-section (CCS) pattern, followed by manual fine polishing with a CCS to a target thickness of <200 nm. Lamellae for the motion experiments in Fig. 4 were milled on a Aquilos cryo-FIB-SEM (Thermo Fisher) as above until 300 nm thickness. They were manually polished with a reduced FIB voltage of 8 kV at 50 pA with 0.5 µs dwell time and 80% beam overlap in x and y to 150–200 nm targeted thickness. Lamellae were not coated.

Carbon-coated (and uncoated control) lamellae were prepared using the Crossbeam 550 (Zeiss) preceded by coating in the EM ACE 600 High Vacuum Sputter Coater (Leica) for sputter-coating with 4 nm of platinum. UltrAufoil R 2/2 200 mesh Au grids were used. Briefly, FIB currents were aligned and the coincident point in the FIB and SEM was found on the grid. GIS coating was performed 2 mm down from coincident point for three 10 s increments with 10 s rest in between. Milling positions were identified in the FIB and SEM and rough-milling in SmartFIB (Zeiss) was set up to mill to ~ 500 nm (using currents 0.5 nA and 0.1 nA) which was followed either an adaptation of 2 kV polishing (see below) or a manual fine polishing at 30 kV with a CCS pattern to a target thickness of <200 nm at a current of 50 pA. Lamellae were 5–12 µm wide.

Low-voltage milled lamellae imaged on the laser phase plate were prepared as described in Hall *et al*. ^38^, except that no over and undertilt was used during 30 kV milling. After automated milling in SmartFIB to a thickness of ~ 500 nm, lamellae were manually milled to 300 nm with 30 kV (50 pA) and then polished with 8 kV (20 pA) to as thin as possible (150–200 nm). The final 2 kV milling step at a 10° over and undertilt was performed at 20 pA with a dose factor of 0.05, pixel spacing of 0.85 (85% beam overlap equivalent) and a dwell time of 0.1 µs and loop scanning.

### Furrow milling

RPE-1 cells expressing centrin-1-GFP were cultured under standard tissue-culture conditions. Quantifoil R1/4 SiO_2_ 200 mesh gold grids were glow discharged for 30 s using an easyGlow (Pelco) and placed in the bottom of a glass-bottom dish (MatTek). Approximately 3 mL of cell suspension at ≈ 2 × 10^5^ cells/mL was pipetted over the grids, and the cells were left to attach and spread in the incubator for 4–6 h. Grids were then blotted for 8 s at 37 °C and 90% relative humidity and plunge-frozen in liquid ethane using an EM GP2 (Leica).

Furrowed lamellae were milled following the procedure of Wang *et al*., ^34^ in a Thermo Fisher Scientific Arctis cryo-PFIB using a 30 kV xenon beam for all milling steps. Lamellae were automatically rough-milled overnight at 0.3 nA to a width of ≈ 12 µm and a thickness of ≈ 1 µm.

The upper surface was then sputter-coated with platinum for 10 min using a 12 kV xenon beam at 0.8 µA. The underside of the lamella, where there was no platinum, was further milled using a current of 100 pA to a total thickness of ≈ 600 nm. A final step of 30 pA milling was performed to mill the furrows. We milled a central furrow 3 µm wide and two 1 µm wide furrows either side, separated by ridges ≈ 2 µm wide (Extended Data Fig. 6a–c). The furrows were milled to a final thickness of ≈200 nm.

Charge measurements were performed using the same conditions as for other lamellae, but the beam diameter was increased to 1.8 µm to allow two ridges to be simultaneously irradiated in the narrow furrows. Ronchigram movies were collected in both the narrow and wide furrows at different distances from a ridge, measured as the distance from the centre of the image to the edge of the closest ridge. All furrow measurements were made on one lamella, with 4 movies each at 400 nm, 600 nm and 1.5 µm from a ridge on one side and 5 in the centre of a 1 µm furrow, 500 nm from the ridges on both sides, and 9 movies were collected on a control lamella from the same grid (Extended Data Fig. 6d). The change in fringe density was compared to that of a control lamella, milled using a standard protocol, where the centre of the beam was 6 µm from the edge of the lamella.

### Conductive coatings

Platinum was tested because it is routinely sputtered onto specimens before milling. ^48^ Among lighter elements, lithium was excluded because of its extreme chemical reactivity and beryllium because of the hazards of occupational exposure. ^49^ Amorphous boron and carbon are semiconductors with similar atomic numbers and densities, and we chose carbon because its conductivity under electron irradiation is well established. ^8,9^ Magnesium and aluminium sputter much faster than carbon, ^50^ and we chose aluminium because its native oxide is thin and self-limiting, whereas magnesium can form much thicker oxide layers. ^51–53^

Carbon was deposited by electron-beam evaporation from a carbon rod in an EM ACE600 (Leica), at 150 W and a deposition rate of 1–4 Å/s, monitored with the quartz crystal thickness monitor (Supplementary Fig. 3), because films deposited more slowly did not conduct (Extended Data Fig. 4). Grids were held at cryogenic temperatures and coated on the foil side. Nominal thicknesses were set to 5 nm unless otherwise stated, which gave thicknesses of 5–8 nm.

For in-chamber sputtering, an aluminium pellet (Kurt J. Lesker; 3 mm diameter, milled to a height of about 1 mm) or a graphite rod (Ted Pella; 3 mm diameter, thinned to about 1 mm with sandpaper) was glued to the sputter needle with epoxy (3M Scotch-Weld 2216 B/A) and inserted through the standard sputter-needle port of the Hydra (Extended Data Fig. 5a). The FIB was defocused to a working distance of 50 mm to minimize magnification, and a rectangular pattern covering the full field of view, including the target and needle, was exposed to the 30 kV xenon beam at 2.5 µA. Deposition rates, estimated from TEM thickness measurements, were 0.015 Å/s for carbon and 0.51 Å/s for aluminium (Extended Data Fig. 5e). Carbon was sputtered for 1 h, and aluminium for times set from this rate to give the thicknesses in Extended Data Fig. 5d.

For platinum sputtering, a platinum aperture on the end of the sputtering needle in a Hydra FIB-SEM was sputtered for variable amounts of time using a 12 kV argon beam at a current of 150 nA.

### Measurement of coating thickness

Coating thicknesses were measured in the TEM from the attenuation of the electron beam due to inelastic scattering. ^54^ Films were deposited onto grids containing a 3 nm continuous amorphous carbon support film. The transmitted electron intensity was measured using a direct electron detector in counting mode with the 20 eV energy-selecting slit either open or inserted. The transmission through each sample was calculated as

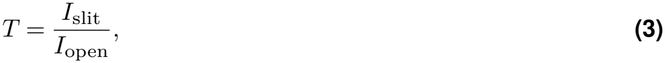

where *I*_open_ and *I*_slit_ are the measured electron intensities with the energy-selecting slit open and inserted, respectively.

Loading a grid into the coating system adds a layer of amorphous ice contamination, so an uncoated control grid was loaded in the same way. Its transmission, *T*_control_, accounts for the carbon support and the contamination, and because transmissions through successive layers multiply, the Beer–Lambert law gives the coating thickness as

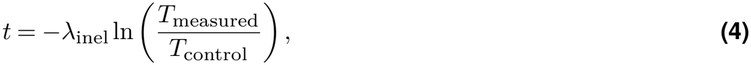

where *λ*_inel_ is the inelastic mean free path of the coating material given in “SNR loss calculations”.

For sputtered coatings, carbon thicknesses were measured from 6 slit-in and slit-out image pairs on a continuous-carbon grid before coating and 16 after coating (Extended Data Fig. 5c), and the aluminium deposition rate from 3 image pairs at each of 0, 30, 120 and 240 s of sputtering (Extended Data Fig. 5e).

This procedure was also used to calibrate the quartz crystal thickness monitor of the evaporator. Carbon films of 2–12 nm nominal thickness were evaporated onto R2/2 Quantifoil grids with 3 nm thick continuous carbon. Their thickness measured in the TEM, using an inelastic mean free path of 186 nm for carbon, correlated closely with the monitor reading (Pearson *r* = 0.98; Supplementary Fig. 3).

### SNR loss calculations

To estimate the loss of SNR resulting from conductive coatings, elastic scattering cross sections were obtained from the NIST Electron Elastic-Scattering Cross-Section Database ^55^ and converted to mean free paths using densities of 0.93 g/cm^3^ for amorphous ice, 1.7 g/cm^3^ for amorphous carbon, 2.7 g/cm^3^ for aluminium, and 21.45 g/cm^3^ for platinum. The resulting elastic mean free paths were 653 nm for amorphous ice, 292 nm for amorphous carbon, 130 nm for aluminium, and 12.7 nm for platinum.

For inelastic scattering, an experimental apparent inelastic mean free path of 395 nm for frozen biological specimens was taken from ref. 54. This value was converted to an effective inelastic scattering cross section and scaled with atomic number, *Z*, using the *Z*^0.5^ presented in ref. 56. The resulting inelastic scattering mean free paths were 186 nm for carbon, 179 nm for aluminium, and 66.5 nm for platinum.

For a coating of thickness *t*, the fractions of electrons remaining without elastic or inelastic scattering were calculated assuming independent Poisson scattering processes:

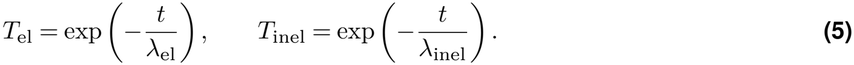

The fraction of electrons remaining unscattered by either process is therefore

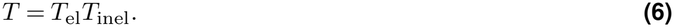

To estimate the corresponding SNR loss, we distinguish between electrons that contribute to the useful image signal and the total number of detected electrons. We assume that elastically scattered electrons are displaced from the useful image signal but remain within the detector acceptance, whereas inelastically scattered electrons are removed by energy filtering. We treat these elastically scattered electrons as white noise, which holds only in the shot-noise-dominated regime of low-fluence imaging. ^57^ Under Poisson counting statistics, 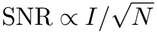, where *I* is the useful signal and *N* is the number of detected electrons.

Under these assumptions, elastic scattering reduces the useful signal by *T*_el_ without reducing the total detected electron count, and therefore reduces the SNR by the same factor. Inelastic scattering reduces both the useful signal and the detected electron count by *T*_inel_, resulting in a SNR reduction of 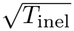. The resulting SNR ratio is therefore

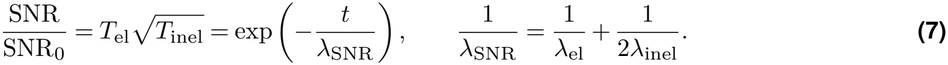

The resulting SNR decay lengths, *λ*_SNR_, were 358 nm for amorphous ice, 164 nm for amorphous carbon, 95 nm for aluminium and 11.6 nm for platinum (Fig. 3b; Extended Data Fig. 5g). A coating of thickness *t* therefore costs the same SNR as *tλ*_SNR,ice_*/λ*_SNR_ of additional ice, which gives the right-hand axis of Fig. 3b.

### Defocused diffraction measurement of charging

Defocused diffraction movies were collected on a Tecnai F20 operating at an accelerating voltage of 120 kV. The beam diameter was set to 1.4 µm in imaging mode, calibrated using the known spacing of a diffraction grating replica. The microscope was then switched to diffraction mode, and the diffraction pattern was defocused to expand the central diffraction spot. In an underfocused diffraction pattern, positive charge on the specimen acts as a converging lens that moves the back focal plane towards the imaged plane and shrinks the central spot, whereas negative charge would enlarge it (Extended Data Fig. 1a,b). ^5^ Measurements were made on BSA specimens on R3.5/1 holey grids and on yeast lamellae milled with gallium or argon ions, prepared as described above. On a BSA holey-grid specimen, 8 movies were collected with the beam in the centre of a hole without irradiating the foil and 5 with the beam overlapping the surrounding foil, all within one area of the grid (Extended Data Fig. 1c). On lamellae, 8 movies were collected from 4 argon-milled lamellae and 8 from 5 gallium-milled lamellae (Extended Data Fig. 1d). To follow charging over repeated exposures, 4 successive movies were collected at the same position on one gallium-milled lamella, with pauses between them (Extended Data Fig. 1e). Movies were recorded using a DE-DirectView direct electron detector in integrating mode at an electron flux of 0.2 e^−^/Å^2^/s, with an exposure time of 15 s and a frame rate of 12.5 frames/s. Frames were summed in blocks of eight to improve the SNR and segmented using Otsu thresholding. The diameter of the resulting thresholded contour was used to determine the apparent beam diameter in each frame and converted to physical units using a pixel size of 6.34 Å/px, calibrated from the diffraction grating replica. Beam diameters are reported relative to the first frame of each movie. To test the effect of deposition rate, a BSA grid was coated with 6 nm of carbon evaporated at 0.2 Å/s, and 9 movies were collected with the beam on the foil and 5 with the beam in the centre of holes, using the same settings (Extended Data Fig. 4). Changes in the measured beam diameter were used as a measure of beam-induced charging.

### Quantitative measure of charging using the LPP

Ronchigrams provide a quantitative measure of both lensing and deflection of the electron beam due to sample charging. To derive this relationship we consider a 1D model where the sample imparts a phase shift to an incident plane wave resulting in an electron amplitude after the sample of,

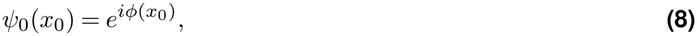

where 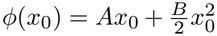 models the first order effects of charging. The linear component of the phase profile 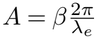 encodes the effect of beam deflection *β* while the quadratic component 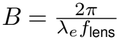 depends inversely on the focal length *f*_lens_ of the lens formed by charging at the sample.

The objective lens performs a Fourier transform of the electron wavefunction such that the wavefunction in the back focal plane is

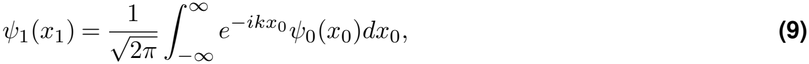

where *k* is spatial frequency and *x*_1_ = *kfλ*_*e*_*/*(2*π*). In the back focal plane, the laser phase plate single laser standing wave imprints a phase shift of 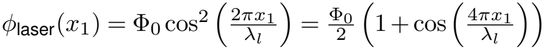 where *λ*_*l*_ = 1064 nm is the laser wavelength and Φ_0_ is the phase shift at the origin of the back focal plane. Ignoring the average global phase of Φ_0_*/*2 imprinted to the wavefunction and defining 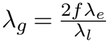 as the “ghost” spacing, the resulting wavefunction immediately after the phase plate is

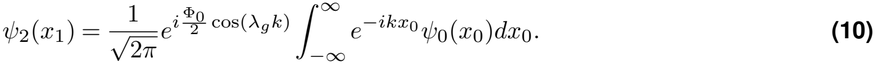

The final projection onto the camera plane after performing a reverse Fourier transform and applying the Jacobi-Anger expansion is a superposition of the original beam and a series of ghosts spaced by *λ*_*g*_.

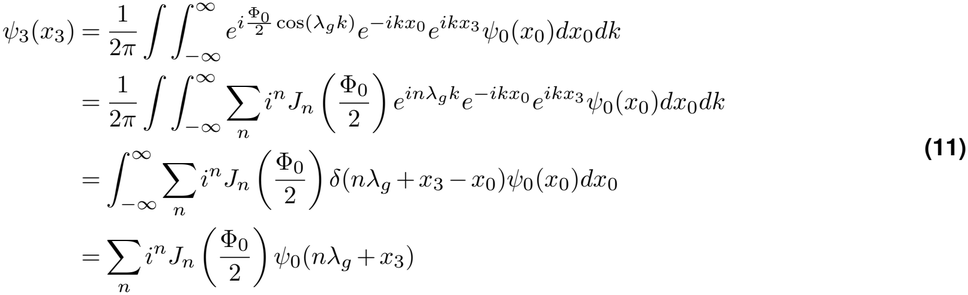

In the last term, we observe that the wavefunction is the sum of the original wavefunction *ψ*_0_(*x*) and ghost terms weighted by the *n*th Bessel function of the first kind *J*_*n*_.

For the crossed laser phase plate the maximum phase shift for each laser is Φ_0_ = *π/*4 so |*J*_*n*_(Φ_0_*/*2) | < 0.02 for |*n*| ≥ 2 and we can reasonably approximate the infinite sum with the three leading terms. Expressing the wavefunction in terms of the sample phase profile 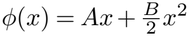,

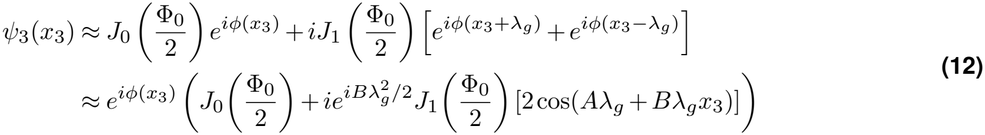

Fully substituting expressions for *A, B, λ*_*g*_, approximating 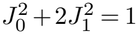, and keeping only the leading terms, the final measured intensity is

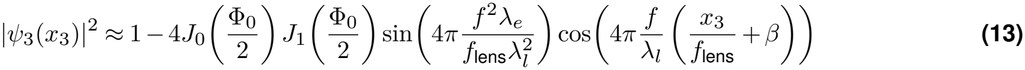

The periodicity of the final term is consistent with the expression for fringe density 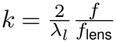 given in Eq. (1) of the main text. The pre-factor terms show that the amplitude of the Ronchigram also depends on sample lensing.

Application of additional beam convergence for measurements of charging thus improves the signal quality for the Ronchigram measurements.

### Modelling lensing from sample charged until electrical breakdown

We model the steady state of charging in an electron microscope as set by the critical field *E*_*c*_ for the dielectric breakdown of ice. In particular we assume that beam induced conductivity creates a central region of uniform potential surrounded by a cone (Fig. 2a; Extended Data Fig. 2b,e).

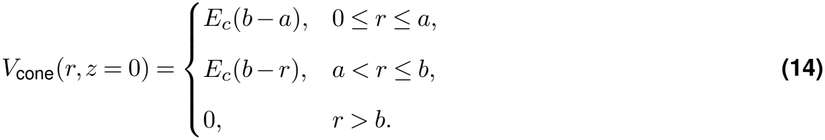

We can write the same potential as the integral of a continuum of disk potentials from R = a to R = b.

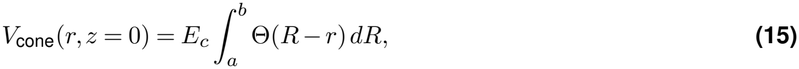

where Θ(*R* − *r*) is the Heaviside step function.

To solve for the lensing effect of this potential, we begin by extending the potential into the volume *z* > 0 by solving Laplace’s equation ∇^2^*V* = 0 in cylindrical coordinates and imposing the known potential *V* (*r, z* = 0) as the boundary condition. With the imposition of azimuthal symmetry, Laplace’s equation in cylindrical coordinates is

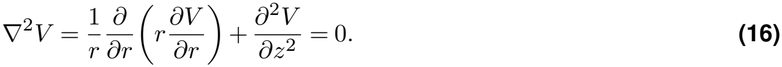

Assuming V(r,z) vanishes as *z* → ∞ and *r* → ∞, the differential equation has the general solution for *z* > 0 in terms of zeroth order Bessel functions of the first kind, ^58^

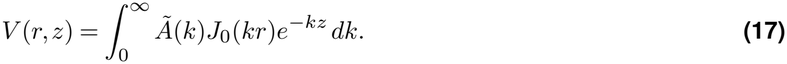

Using the orthogonality relation 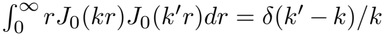 for Bessel functions, we can compute the coefficients in terms of the potential *V* (*r*) at *z* = 0,

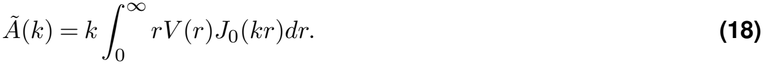

Evaluating this expression for a step potential *V*_step_(*r*) = *V*_0_Θ(*R* − *r*) yields,

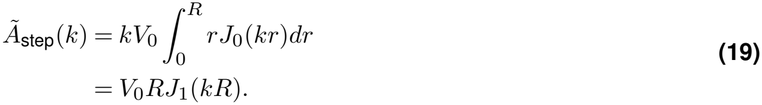

This allows us to express the solution for the more general flat-topped cone potential given in Eq. (15) as

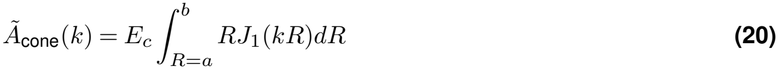

We next compute the projected potential 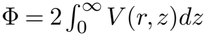 for the step potential

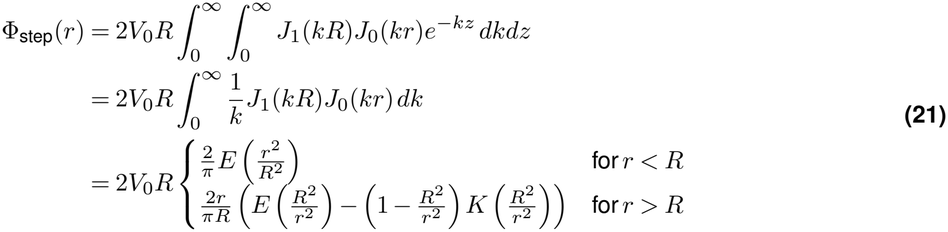

Here *K*(*m*) and *E*(*m*) are complete elliptic integrals for the first and second kind and are defined respectively as

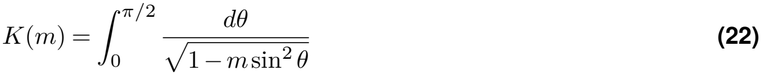

and

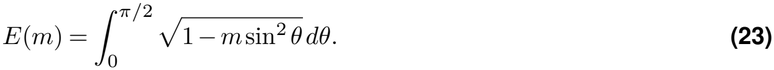

In particular, we are interested in expanding Φ_step_ near the origin. We use the power series expansion for *E*(*m*)

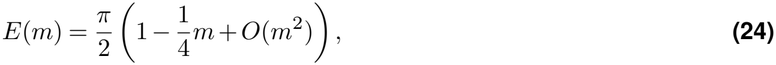

yielding a thin lens approximation for the full field of

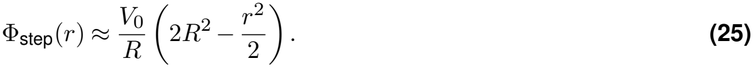

After extending to the cone potential the projected potential near the origin is

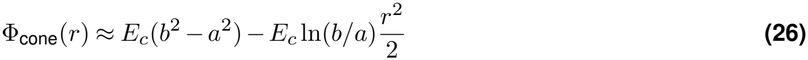

To compute the focal length we need to compute the deflection angle as a function of impact parameter r. To do so we compare the impulse Δ*p* imparted by potential to the initial momentum *p*. The impulse is due to the gradient of the projected potential acting over a time inversely proportional to the velocity 1*/v*.

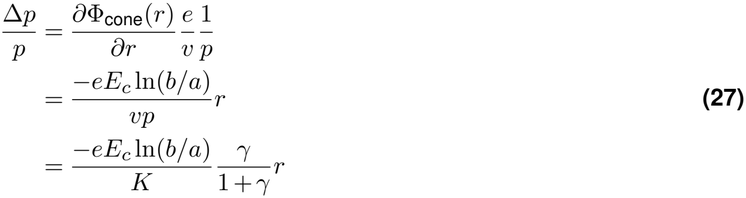

In the final line we substitute in the electron kinetic energy *K* to get an intuitive expression for the focal length

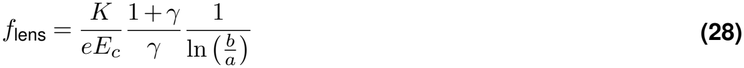

For an electron energy of *K* = 300 keV, *γ* = 1.59. Thus the focal length is

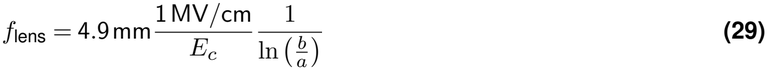

To test the model, a 1 µm beam was stepped across a 3.5 µm hole in a BSA specimen in 140 nm steps, and Ronchigram movies were recorded at each position (300 kV; 5 s exposures fractionated into 50 frames at ~ 1 e^−^/Å^2^/s, ~ 5 e^−^/Å^2^ per position) (Fig. 2b; Extended Data Fig. 2c–i). Each position was approached from the same direction to avoid stage backlash, and the stage was allowed to settle for 30 s before recording. On lamellae, the same measurement was made at positions at increasing distance from the lamella edge, in 110 nm steps (Extended Data Fig. 3).

### Theoretical calculations of lensing induced motion

In traditional cryo-EM performed at a defocus *Z*, beam deflections Δ*θ* due to charging lead to apparent motion of

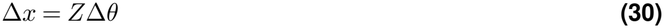

When the deflection is due to lensing Δ*θ* = *r/f*_lens_ where *r* is the distance from the centre of the beam to the patch of interest in the image. The total patch motion is thus

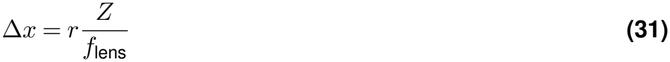

### Theoretical calculations of spatially varying phase shift

When the electron beam is only slightly off-plane, the amplitude of the Ronchigram given by Eq. (13) is small and the image can be modelled locally as a phase contrast image where the alignment to the laser varies spatially across the image. The rate at which this alignment varies across the image is given by the residual Ronchigram fringe density *k*.

For either a single phase plate or a crossed phase plate, the radially averaged phase shift is identical. Thus, for simplicity, we start from a 1D model of a single laser phase plate with a maximal phase shift of 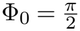,

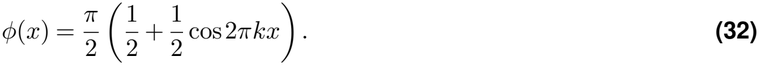

The radial average of this is obtained by substituting *x* = *r* cos *θ* and averaging over all angles:

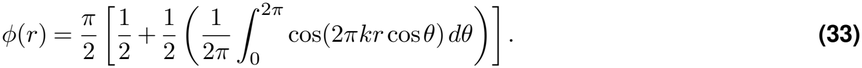

The integral simplifies using the following identity

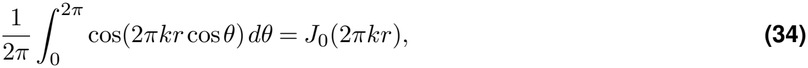

for the zeroth-order Bessel function of the first kind *J*_0_. Thus the radially averaged phase shift simplifies to

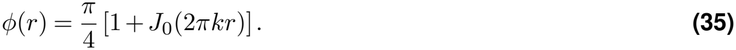

for residual lensing that results in a Ronchigram fringe density of *k*. The equation is valid for either a single phase plate or crossed phase plate with a maximum phase shift of Φ_0_ = *π/*2.

The focal length was obtained from the measured fringe density by inverting Eq. (1), *f*_lens_ = 2*f/*(*λ*_*l*_*k*), giving 2.6 mm for uncoated and 64 mm for carbon-coated lamellae (Supplementary Fig. 1b). Requiring the phase shift 200 nm from the beam centre, the edge of a 400 nm field of view, to stay within 5% of its maximum gives *J*_0_(2*πkr*) ≥ 0.9, or *k* ≤ 0.51 µm^−1^, which sets the threshold for stable LPP imaging in Fig. 3e (Supplementary Fig. 1a).

### Local motion data collection

Data were collected on yeast lamellae that were either uncoated or coated with 8 nm of carbon on one side. Images were collected on a Thermo Fisher Scientific Titan Krios G3 operating at an accelerating voltage of 300 kV, a magnification of 64,000×, corresponding to a calibrated pixel size of 1.31 Å. The illumination beam had a diameter of 1.1 µm and was larger than the camera field of view. Movies were recorded on a Gatan K3 camera in CDS mode using a Gatan energy filter with a 20 eV slit. Each movie was acquired with a 3 s exposure at a total fluence of 10 e^−^/Å^2^, divided over 20 frames.

To measure the dependence of charge-induced motion on defocus, after a 10 e^−^/Å^2^ pre-exposure to relax physical stress, a view image was first collected at a magnification of 3600× to discharge the lamella. A record image was then collected at the desired defocus. The same location was imaged at each defocus, with a view image collected between record exposures to discharge the lamella before the subsequent measurement. Defocus series at − 10, − 5, +5 and +10 µm were collected at 10 positions on an uncoated lamella and at 6 positions on a carbon-coated lamella (Fig. 1e, Fig. 4a–d, Extended Data Fig. 7a–d). Motion was estimated using *torch-motion-correction* ^59^ with a spline grid of resolution 20 × 4 × 4. The mean of this deformation field per-frame was taken as the global motion, and the local motion was the total motion minus the global motion. The physical component of charge-induced motion was calculated as the zero defocus term from a linear fit to the local motion vs defocus plot. Local radial motion was the component of the local motion directed away from the image centre, with outward motion positive, evaluated at 0.2 µm from the centre by averaging grid points at this radius. The dependence of global motion on defocus was assessed from the coefficient of determination, *R*^2^, of a linear fit of the final global motion against defocus at each position, which has an expected value of 1/3 for four defocus values when there is no dependence on defocus (Extended Data Fig. 7a,b). To test whether the physical component reflected continued stress relaxation, it was calculated separately for exposures grouped by the fluence each position had received beforehand (Extended Data Fig. 7c).

To measure the effect of imaging at different positions on charge dissipation (Extended Data Fig. 7g–i), a view image was first collected to discharge the lamella. The experiment was carried out twice on one uncoated lamella, each time with a main position near the centre of the lamella and other positions at 1, 2 or 3 beam diameters from it. Record images were collected immediately after a view image at each site to establish a baseline level of charge-induced motion. After another view image, a record image was then collected at the main position using the same acquisition conditions described above, with a defocus of − 5 µm. A second record image was subsequently collected at a position one beam diameter (1.1 µm) from the original position. The original position was then imaged again. The lamella was then discharged with a view image, and the procedure was repeated for the positions at the other distances. Local motion at each position was expressed relative to that measured at the same position directly after discharging, as the ratio of cumulative local motion at each accumulated fluence (Extended Data Fig. 7h,i).

To measure the dependence of charge-induced motion on lamella tilt (Fig. 4e,f, Extended Data Fig. 7e), one position on one uncoated and one position on one carbon-coated lamella were imaged over a range of tilts, with a view image collected before each record image to discharge the lamella. The stage was initially tilted to − 12°, such that the lamella was nominally perpendicular to the electron beam. Two record images were collected at this position, at +10 and − 10 µm defocus. The stage was then tilted to 3°, 18°, 33°, and 48°, with two record images collected at each tilt angle at the same defoci. The direction of the physical component was measured as the signed angle between the mean physical displacement and the tilt axis, with positive towards the grid (Extended Data Fig. 7e). Fringe density against tilt was measured at one position on one carbon-coated lamella with the crossed LPP from − 45° to +45° in 3° steps, under the conditions described in “LPP carbon and Al charge measurement”, and is plotted against the tilt of the lamella (Extended Data Fig. 7f).

### Single-particle motion experiment

UltrAuFoil R2/2 200 mesh Au grids were glow discharged using an easyGlow (Pelco) with the standard run. 3 µL of Vitroease apoferritin (Thermo Fisher Scientific, catalog number A51362) at 3.5–4.0 mg/mL was applied to the foil side of each grid and blotted for 10 s using an EM GP2 cryo-plunger (Leica) before plunge freezing in liquid ethane. Carbon-coated grids were coated on the foil side with 6 nm of carbon by electron-beam evaporation at a rate of approximately 2 Å/s, as described in “Conductive coatings”. Control grids were prepared identically but not coated.

Data were collected on the Titan Krios G3 under the imaging conditions described in “Local motion data collection”, with a beam diameter of 2.4 µm, larger than the 2 µm holes so that the foil was irradiated together with the ice. Movies were recorded at a defocus of − 5 µm with a total fluence of 17.5 e^−^/Å^2^ divided over 40 frames. Eighteen movies were collected on carbon-coated grids and five on uncoated grids. Motion was estimated, and local radial motion calculated, as described in “Local motion data collection”.

### Cryo-ET data collection

Tilt series were collected on a Thermo Fisher Scientific Titan Krios G3i operating at 300 kV, equipped with a Gatan energy filter set to a 20 eV slit width and a Gatan K3 direct electron detector. Movies were recorded as super-resolution TIFF files in correlated double sampling (CDS) mode at a nominal magnification of 64,000 ×, corresponding to a pixel size of 1.31 Å (0.6535 Å super-resolution pixel), with a beam diameter of 1.1 µm. Data were collected with SerialEM 4.3^60^ and PACEtomo 1.9.2c, ^35^ acquiring 4–11 targets per lamella in parallel using beam-image shift. Tilt series were collected with a dose-symmetric scheme with a group size of 2 and a 3° increment, covering ± 57° around the starting angle (39 tilts). To compensate for the lamella pretilt, measured by PACEtomo as 12.4–14.8°, the starting angle was − 12° for the uncoated lamellae (tilt range − 69° to +45°) and +12° for the coated lamellae, which were loaded with the opposite pretilt (tilt range − 45° to +69°). Each tilt was recorded with an exposure time of 0.83 s divided into six frames, at a fluence of 3.0 e^−^/Å^2^ per tilt (0.5 e^−^/Å^2^ per frame), giving a total fluence of ≈ 117 e^−^/Å^2^ per tilt series. Target defocus values were cycled across the targets of each lamella between − 4 and − 5 µm in 0.5 µm steps. In total, 53 tilt series from six uncoated lamellae on two grids and 29 tilt series from four coated lamellae on one grid were used for analysis.

### Conventional Cryo-ET data processing

Each lamella was processed separately with *WarpTools* 2.0, ^61^ using the same parameters for both conditions. The gain reference was converted from the session’s DM4 gain reference to MRC and flipped in Y. Movies were motion-corrected with *fs_motion_and_ctf* using a 1 × 1 × 6 motion grid, and the CTF of each tilt image was estimated on a 2 × 2 spatial grid from the frame sums, fitting to 7 Å with a maximum defocus of 8 µm. To measure global and local motion, motion correction was repeated for all movies with *fs_motion* using a 4 × 4 × 6 motion grid. For each movie, the cumulative global motion was calculated as the summed frame-to-frame displacement of the global motion, and the cumulative local motion as the summed frame-to-frame displacement of the local motion, averaged over grid points. Movies were grouped by tilt relative to the starting tilt, and means with 95% confidence intervals across tilt series were calculated for each tilt angle. Specimen thickness was estimated for every tilt series from the image at the first tilt with *CTFFIND5* (version 5.0.2; Extended Data Fig. 8a). ^62^ For each tilt series, the three motion-corrected tilt images closest to the lamella flat angle were used. Averages of odd and even frames were also written for half-tomogram reconstruction. Tilt series were imported with a fluence of 3.0 e^−^/Å^2^ per tilt, without excluding any tilts, and aligned by patch tracking in *IMOD* 5.1.1^63^ through *ts_etomo_patches*, at 10 Å/pixel with a patch size of 2,000 Å and an initial tilt-axis angle of 86.6°. One tilt series in which patch tracking failed was re-aligned with a patch size of 3,000 Å. The defocus handedness was determined and corrected with *ts_defocus_hand*, and the CTF was estimated per tilt series with *ts_ctf*, fitting to 7 Å with a maximum defocus of 8 µm. For visualization only, tomograms were denoised and the missing wedge filled in using *IsoNet2*. ^64^

Tilt-series alignments were then refined with *MissAlignment* 0.2.0. ^65^ After alignment refinement, the CTF was re-estimated, and tomograms were reconstructed at 10 Å/pixel with dimensions of 753 × 535 × 327 nm.

Ribosomes were located with *WarpTools ts_template_match* in the 10 Å/pixel tomograms using the map of the yeast 80S ribosome EMD-4474^66^ as a template, a template diameter of 300 Å, an angular step of 7.5° with C1 symmetry, and a minimum peak distance of 200 Å. Peaks with a template-matching score of ≥ 1.8 were exported as 2D particle series at 4 Å/pixel in 160 × 160 pixel boxes.

Particle series were merged per condition and refined in *RELION* 5.0^67^ with *relion_refine*, using gold-standard half sets. The initial reference was a ribosome reconstruction from an independent lamella dataset, low-pass filtered to 30 Å. The refinements converged at 8.7 Å (uncoated) and 10.0 Å (coated) without masking.

Each condition was refined separately in *M* 2.0. ^68^ The species were initialized from the *RELION* half maps, resampled to 1.9605 Å/pixel and low-pass filtered to 10 Å, with a binary ribosome mask, a particle diameter of 300 Å and C1 symmetry. CTF parameters were refined only once the species resolution was better than 10 Å. The refinement used seven stages: (1) image warping on a 6 × 4 grid, particle poses and an exhaustive defocus search; (2) as (1), with a local defocus search; (3) as (2), adding stage angles; (4) particle poses after estimating per-tilt-series weights; (5) particle poses after estimating per-tilt weights; (6) as (3), after resampling particle trajectories to two temporal samples; and (7) particle poses, anisotropic magnification and third-order Zernike aberrations. The global resolutions reported by *M* were 4.04 Å (uncoated) and 4.13 Å (coated).

All maps were post-processed with *relion_postprocess* using one soft mask for both conditions, made from the binary *M* mask of the uncoated species extended by 3 pixels with a 6 pixel soft edge, and an ad hoc *B*-factor of − 100 Å^2^. Resolution was determined from the masked FSC between half maps at the 0.143 threshold, and masking effects were assessed from the FSC of phase-randomized masked half maps, as calculated by *relion_postprocess*. With this mask, the final maps reached 4.14 Å (uncoated, 25,835 particles) and 4.20 Å (coated, 10,982 particles). *B*-factors were estimated by random selection of particle subsets following Rosenthal and Henderson with 5 independent replicates of each size. ^36^ For each subset, the complete *M* protocol above was repeated, so that each subset refined its own particle poses and tilt-series parameters. The resolution of each subset was determined with *relion_postprocess* and the common mask as above, and the full dataset was included as the largest point. *B* was calculated as *B* = 2*/m*, where *m* is the slope of an unweighted least-squares fit of 1*/d*^2^ against ln *N* over all subsets, and its 95% confidence interval was propagated from the 95% confidence interval of the slope. Maps at matched particle number are subsets with *N* = 8,000 (Extended Data Fig. 8f).

Local resolution of the subtomogram averages was estimated with *RESOLVE* 0.2.1^69^ using the Refined-Maps configuration on the two half maps of each *M* species, with the species mask as the signal mask. For figures, the filtered maps were multiplied by their binary masks and displayed in *ChimeraX* 1.10.1^70^ as surfaces coloured by local resolution between 4 and 10 Å and clipped through the map centre.

To compare individual tomograms, odd and even half tomograms were reconstructed with *WarpTools ts_reconstruct* from the odd- and even-frame averages of each tilt, using the final tilt-series parameters from *M*, at 6.535 Å/pixel and with the same dimensions as the tomograms used for template matching. Local resolution was estimated for each pair of half tomograms with *RESOLVE* using the Tomograms configuration with the –fast option. For each tomogram, we report the median of the local-resolution map within the lamella. The lamella was segmented in the 10 Å/pixel tomograms with *torch-segment-tomogram-boundaries* ^59^ using the pretrained model (Zenodo, doi:10.5281/zenodo.17344782), and the mask was mapped onto the local-resolution map by nearest voxel. Orthoslices show the central *XY, XZ* and *YZ* planes of each local-resolution map; averages over tomograms are the voxel-wise median of these planes.

### LPP charge measurements

Data were collected on 3.5 µm hole-diameter BSA grids with different coatings. Data were collected on a ThermoFisher Scientific Krios G4 microscope equipped with a transfer lens module and crossed laser phase plate. The beam diameter was set to 1 µm and the magnification 88,000×. Movies were collected and saved as TIFF files using SerialEM ^60^ on a Gatan CELTIC or K3 direct electron detector operating in counting mode. Movies were recorded with an exposure time of 3 s and an electron flux of ≈ 5 e^−^/Å^2^/s, with 150 frames per movie for evaporated carbon and 224 for sputtered coatings and furrowed lamellae.

After aligning the back-focal plane of the electron beam to the plane of the lasers over vacuum, the C3 offset was adjusted so there were approximately 6.5 fringes/micron over vacuum.

Positions were selected in the centre of holes, with one movie per position, and one to three vacuum movies were recorded with each set as a reference. For evaporated carbon, each thickness was coated on a separate grid, and 6 movies were collected at each of 3.0, 4.5 and 7.4 nm and 3 on the uncoated grid (Fig. 3d). For sputtered carbon, 4, 5 and 4 movies were collected in regions of one grid with thicknesses of 4, 5 and 6 nm (Extended Data Fig. 5c). For sputtered aluminium, each thickness was coated on a separate grid, and 6 movies were collected at each of 0, 1.5, 3 and 6 nm and 5 at 12 nm (Extended Data Fig. 5d).

Fringe density was measured by first binning the frames in x and y by 64× and subtracting the mean. The frames were zero-padded to 4096 × 4096 pixels before being Fourier transformed. The DC region was masked and the two dominant peaks selected. The two peaks were converted to a spatial frequency using the calibrated pixel size, and the mean magnitude of the two vectors was calculated.

Lamellae were measured with the same analysis (Fig. 1d), using 14 movies at separate positions on one uncoated lamella and 5 on one lamella from a separate grid coated with 6 nm of carbon. Each movie had 50 frames and used the same data collection parameters. Charging was taken as the mean fringe density of the final three frames minus that of the vacuum reference.

### LPP Pt charge measurement

For the charge measurements on platinum, the same data collection conditions were used, but with only a single laser cavity turned on and 300 frames per movie. Thirteen movies were analysed on the platinum-coated specimen and 11 on an uncoated specimen (Extended Data Fig. 5b). The same analysis scripts were used but only a single dominant peak was selected.

### LPP lamellae data collection

Data were collected on a ThermoFisher Scientific Krios G4 microscope equipped with a transfer lens module and a crossed laser phase plate, described in ref. 31. The beam diameter was set to 700 nm and the magnification 88,000×. The magnification was calibrated to a pixel size of 0.973 Å using images of the gold foil on a HexAuFoil grid and the program *magCalEM*. ^71^ The laser power was set to a total nominal phase shift of 75°. For each lamella, a single sacrificial region was used to align the electron beam back-focal plane to the plane of the laser. The electron beam was then positioned at the centre of a laser antinode by visually maximizing the image contrast. A consistent C3 offset was applied to move the back-focal plane off the laser plane and acquire a Ronchigram. The fringe density and beam position in this Ronchigram were used to record the reference fringe density and antinode position corresponding to the calibrated maximum phase shift.

Movies were collected and saved as TIFF files using SerialEM ^60^ on a Gatan CELTIC direct electron detector operating in counting mode, with the Gatan energy filter set to 20 eV slit width. Movies were recorded with an exposure time of 8 s at an electron flux of 7.0 e^−^/Å^2^/s, corresponding to a total fluence of 56 e^−^/Å^2^ and 0.85 e^−^/Å^2^/frame. Images were collected at 33 and 39 positions on two lamellae from one grid, using stage movements between positions. The nominal defocus varied from approximately − 0.5 to +0.5 µm across the lamellae. For each primary image, a second image was collected at the same position using identical acquisition conditions but with an additional 1.5 µm of underfocus. The additional underfocused image was used for CTF and phase-shift estimation. Following each pair of micrographs, a Ronchigram was collected with an exposure time of 0.013 s. The Ronchigram was used to determine the position of the electron beam relative to the calibrated laser antinode and to quantify the fringe density for each image (Fig. 5c).

### LPP lamellae data processing

Movies were motion-corrected by patch-based alignment in *MotionCor3*, ^72^ using a 5×5 patch grid, and the global motion of each movie was taken from the full-frame alignment (Extended Data Fig. 9b). The defocus and phase shift of the more underfocused image in each image pair were estimated using *CTFFIND5*, ^62^ and the defocus of the primary image was taken as 1.5 µm closer to focus. The PDB models used for the template generation of the LSU and SSU are as described in ref. 37. Briefly, the PDB model of the nonrotated 80S ribosome, 6Q8Y, ^66^ was separated into LSU and SSU models. The SSU model was further modified to remove the head domain, leaving the body, platform, and shoulder. The models were aligned using *ChimeraX*, ^70^ with the complete 80S ribosome centred at the origin. Using a pixel size of 0.973 Å, a 512 × 512 × 512 voxel map of the LSU was simulated using the program *ttsim3d*. ^59^ There was no re-centring of the molecule and atomic *B*-factors from the PDB were scaled by 0.5, with no additional global *B*-factor.

*Leopard-EM match_template* was first run on three micrographs using the LSU map to obtain an initial set of particle positions and orientations. The orientations were sampled uniformly using a *ψ* step of 1.5° and a *θ* step of 2.5° with C1 symmetry. The defocus search range was selected based on the specimen thickness estimated by *CTFFIND5*, with a defocus step size of 200 Å. For *match_template*, the phase shift was fixed at 75° rather than being refined jointly with defocus because phase-shift estimates become unreliable when both parameters are simultaneously optimized. The resulting peaks were filtered using a mask radius of 10 pixels and supplied to *Leopard-EM optimize_template* to refine the effective pixel size. This procedure gave an optimized pixel size of 0.98 Å.

*match_template* was then run on 69 of the 72 primary micrographs using the optimized pixel size and the parameters described above, with 3 excluded due to large ice contamination. The same initial search procedure was used for both the LSU and SSU templates. Ten micrographs, 7 of which had no more than one LSU peak, were not taken further. LSU peaks in the remaining 59 micrographs were refined using *Leopard-EM refine_template* with a defocus search range of − 100 to 100 Å in 20 Å steps, an extracted box size of 518 × 518 pixels, and angular refinement steps of 0.05°. Micrographs with more than 10 refined LSU peaks above a z-score of 10 were kept for analysis, giving 36 micrographs, 14 and 22 from the two lamellae (Fig. 5c–e, Extended Data Fig. 9g). The 23 micrographs that failed this criterion were likely affected by ice contamination or poor CTF fits. A phase shift search was also performed as a final step in refinement (Extended Data Fig. 9g). For micrographs in which the refined peaks accumulated at the boundary of the initial defocus search range, *refine_template* was rerun using an expanded defocus range until the estimated defocus converged. *match_template* was then rerun with the defocus search centred on the converged value.

For the SSU search, 6 micrographs with a mean phase shift below 65°, estimated from the Ronchigrams, were excluded, leaving 30 micrographs. The constrained search for the SSU was performed following the same procedure described in ref. 37. Briefly, the rotation axis required to transform the rotated PDB model 3J77 into the nonrotated model 3J78 was used to define the constrained search coordinates. Four successive searches were performed using *Leopard-EM constrained_search*. The first search was performed over the *Z* axis (*ψ*), spanning − 13 to 2.5° in 1° steps. The second search used the orientations from the first search and was performed over the *Y* axis (*θ*), spanning − 6.0 to 4.0° in 1° steps. The third search refined both angles over a range of − 5 to 5° using 0.5° steps. The final search refined both angles over a range of − 0.5 to 0.5° using 0.1° steps and included a defocus search from − 100 to 100 Å in 20 Å steps SSUs were found in 29 of these micrographs, which contained 6,533 LSUs, 2,756 and 3,777 from the two lamellae (Extended Data Fig. 9a), and a threshold chosen from a false positive rate of 1 in 200 particles gave 3,894 SSUs for classification.

For 3D reconstruction, LSU positions and orientations from the *Leopard-EM* results files were used to extract particles in 512 × 512 pixel boxes. Particles were normalized to have a mean of zero and a standard deviation of one. RELION-compatible STAR files were generated from the *Leopard-EM* results files. Ribosomes were classified as rotated or nonrotated according to the rotation angle of the SSU, with rotations of ≥ 4° classified as rotated (1,040, 26.7%) and rotations of < 4° classified as nonrotated (Extended Data Fig. 10a). Separate 3D reconstructions were generated for the rotated and nonrotated particles using the *RELION reconstruct* program. ^73^ The resulting maps were low-pass filtered to 30 Å and used to generate masks for the full 80S ribosome in RELION. A separate mask for the SSU body was generated from the simulated SSU map. Post-processing was performed in RELION using an automatically determined *B*-factor to generate the masked maps and estimate their resolution (Extended Data Fig. 10b). The resulting maps were low-pass filtered to 8 Å for visualization. Local resolution was estimated using *RESOLVE* (Extended Data Fig. 10c). ^69^

### Statistical analysis

Unless stated otherwise, points and lines are means, and error bars and shaded regions are 95% confidence intervals of the mean, calculated from the *t*-distribution with *n* − 1 degrees of freedom. Fits are least-squares fits, and fitted parameters are given with 95% confidence intervals from the fit. Lamella thickness, defocus and local resolution were compared between uncoated and coated lamellae with two-sided Mann–Whitney *U* tests, which do not assume normality, using tilt series as the unit of comparison (53 uncoated and 29 coated, Extended Data Fig. 8a,b,d). *U* is the smaller of the two statistics, and effect sizes are given as rank-biserial correlations, *r* = 2*U*_uncoated_*/*(*n*_uncoated_ *n*_coated_) − 1, which are positive when uncoated values tend to be larger. No correction for multiple comparisons was applied. Box plots show the median and interquartile range, with whiskers extending to the furthest point within 1.5× the interquartile range.

### Use of artificial intelligence

Claude Opus 5.5 was used for proofreading during manuscript preparation and to assist with data analysis, including writing analysis and plotting code and checking statistical reporting. All AI-assisted text, code and analyses were reviewed and verified by the authors, who take full responsibility for the content of this manuscript.

## Data Availability

Subtomogram averages of the yeast 80S ribosome from uncoated and carbon-coated lamellae, with half maps and masks, have been deposited in the Electron Microscopy Data Bank (EMDB) under accession codes EMD-XXXXX (uncoated) and EMD-XXXXX (carbon-coated). Raw tilt series and LPP micrographs, with the associated Ronchigrams and template-matching results, have been deposited in the Electron Microscopy Public Image Archive (EMPIAR) under EMPIAR-XXXXX and EMPIAR-XXXXX. Ronchigram, defocused-diffraction and motion-analysis data are available from Dryad (XXXXXXX). Previously published structures used in this study are available from the Protein Data Bank under accession codes 6Q8Y, 3J77 and 3J78.

## Code Availability

Code for Ronchigram fringe fitting, motion analysis, SNR-loss calculations, defocused diffraction data fitting, and the charging model is archived on Dryad (XXXXXXX).

## Acknowledgments

The authors would like to thank Patricia Grob for support and guidance with collecting the defocused diffraction data. Elizabeth Montabana and Misha Kopylov from Biohub for their support with the laser phase plate data collection. Kedar Sharma, Rick Hooy, and Paul Tobias from Cal-Cryo for their support with the tomography data collection. Misun Kang and Danielle Jorgens from EML, Nikki Jean and Suzanne Enos from Biohub and David Bulkeley and Glenn Gilbert from UCSF for their support with FIB milling and sample preparation. We thank Jonathan Remis, Ian Hicklin, and Jeremy Axelrod for their support with laser phase plate experiments, and Josh Hutchings for his advice with data processing. We would like to thank Robert Glaeser and Radostin Danev for insightful discussions about carbon coating. This project was funded in part by grant numbers 2021-234606, 2025-358053, and 2025-367757 from the Chan Zuckerberg Initiative DAF, an advised fund of Silicon Valley Community Foundation. The project was further supported by Biohub (Imaging Residency award CON-010227), NIH Director’s New Innovator Award DP2GM159184, National Institutes of Health grant R01GM126011, Gordon and Betty Moore Foundation grant 9366, Lawrence Berkeley National Laboratory Directed Research and Development Program grant 25-111, and Cooperative Research and Development Agreement award AWD00004352 (to HM). BAL is a Shurl and Kay Curci Scholar and a Searle Scholar, JLD is supported by a Helen Hay Whitney Fellowship, LNH is supported by the NSF, and PNP was supported by a National Institutes of Health fellowship F32GM149186.

## Author Contributions

J.L.D., E.S.C., L.N.H. and B.A.L. wrote the manuscript, with input from all authors. J.L.D., L.N.H, and H.C. developed and performed e-beam carbon coating of lamella. L.N.H. and H.C. prepared yeast samples and milled lamellae, with support from G.A.G. and J.L.D. J.L.D.. L.N.H. and G.A.G. performed FIB sputter coating and furrow milling. J.L.D. and L.N.H. performed defocused-diffraction experiments, including sample preparation, data collection and analysis. E.S.C., H.C, J.T.Z. and P.N.P performed initial experiments identifying the impact of charging on LPP imaging. E.S.C. developed the Ronchigram analysis and the breakdown-limited model of charging, with contributions from J.L.D, H.C., J.T.Z., P.N.P and H.M. J.L.D. and E.S.C. collected and analysed the lamella and single particle motion data. J.L.D. collected and processed the cryo-ET data and performed subtomogram averaging. J.L.D., E.S.C., Y.Y., P.K.O., A.C. and H.C. collected the final LPP data for 2DTM, and J.L.D. processed it. B.C., D.A.A., H.M. and B.A.L. supervised the work and acquired funding.

## Extended Data

**Extended Data Fig. 1.**
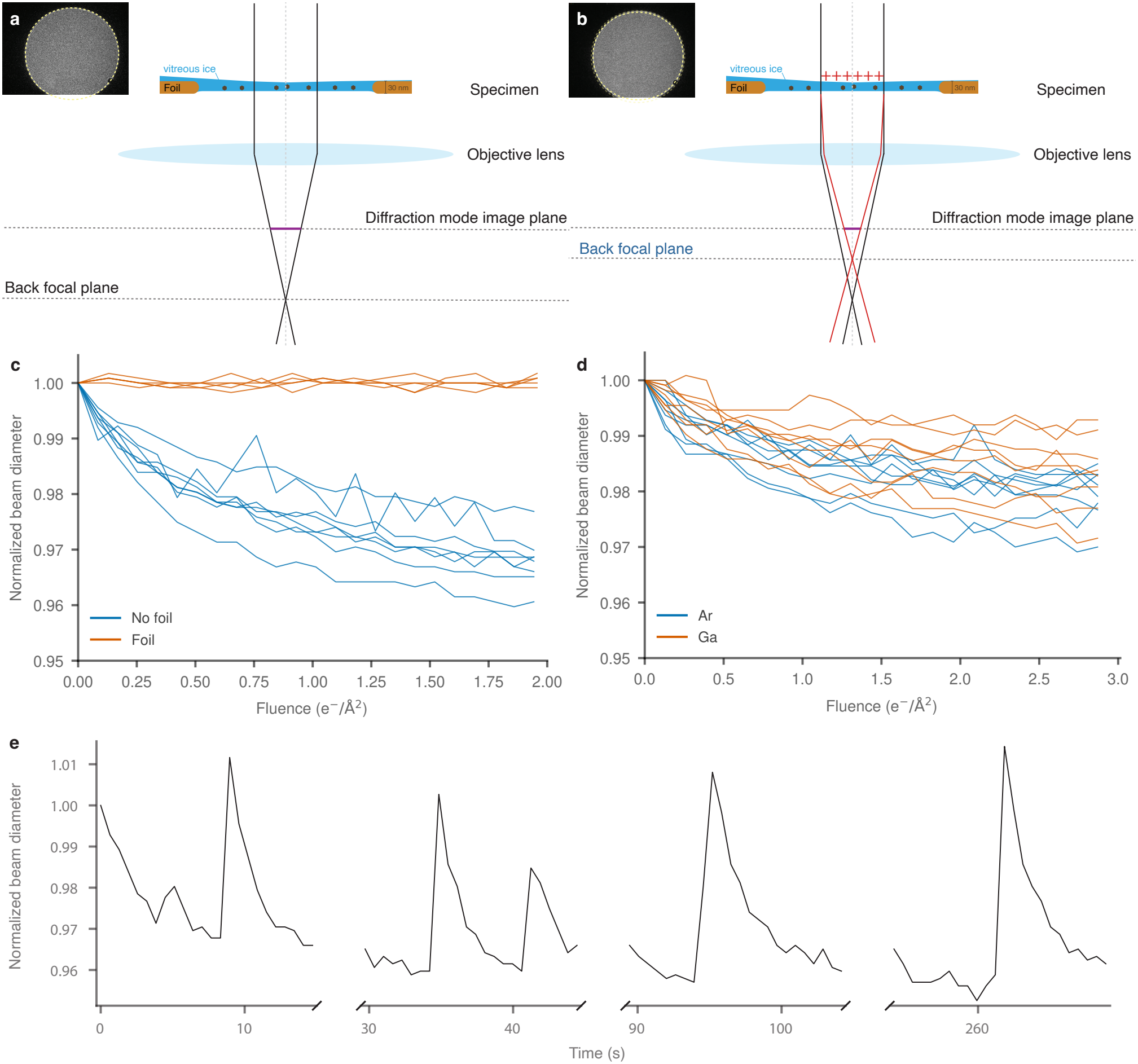
Lamellae accumulate charge under TEM irradiation. **a**, With the TEM in diffraction mode, we move the plane imaged by the camera above the back focal plane by underfocusing the diffraction pattern. **b**, When the specimen accumulates positive charge under electron beam irradiation, the back focal plane moves closer to the plane being imaged, causing the measured beam size to reduce. **c**, Plot of the beam diameter, relative to the first frame, against fluence when the beam is in the center of the hole, not irradiating the foil (blue) and when the foil is irradiated along with the ice (orange). **d**, Plot of the beam diameter, relative to the first frame, against fluence when imaging lamellae milled with either gallium ions (orange) or argon ions (blue). **e**, Scatter plot of the beam diameter, relative to the first frame, vs exposure time for a lamella imaged in diffraction mode at an underfocus. The breaks in the x axis represent pauses between successive exposures at the same position. The lamella was repeatedly discharging and recharging during the exposure, and maintained its charge between exposures.

**Extended Data Fig. 2.**
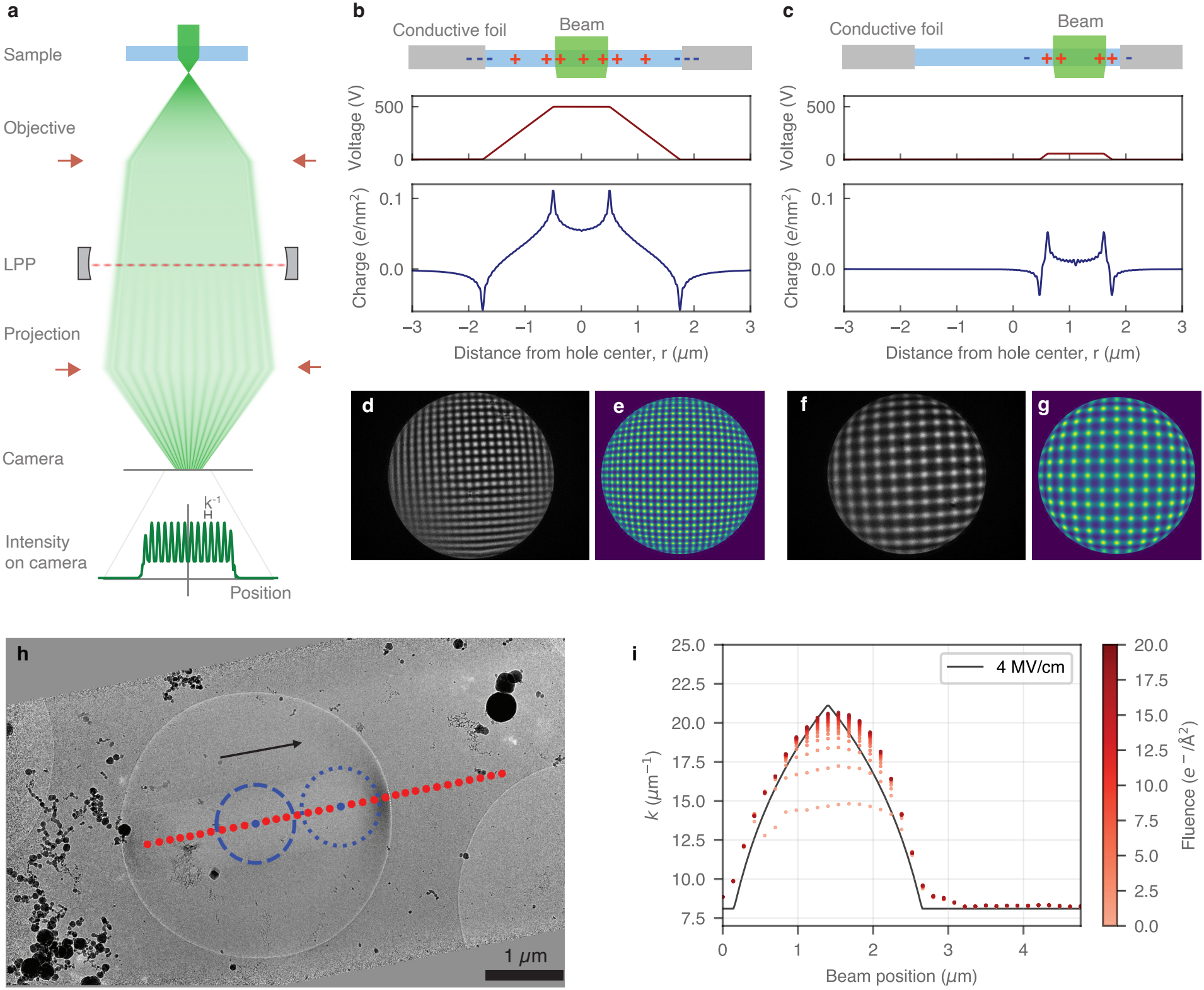
Modelling charging as a function of distance to conductive foil. **a**, Simulation of the propagation of a 1 µm diameter electron beam through a charged sample with an effective focal length of f = 0.98 mm. From the position and periodicity *k* of the resulting Ronchigram intensity pattern we measure the deflection and lensing at the sample. **b**, Model of surface potential and associated charge density for a 1 µm beam incident on the center of a 3.5 µm hole. **c**, Ronchigram image of electron beam at the center of the hole. **d**, Modelled image for a beam at the center of the hole, including effects of higher order lensing. **e**, Model of surface potential and associated charge density for a 1 µm beam incident 140 nm from the edge of a 3.5 µm hole. **f**, Ronchigram image of electron beam incident 140 nm from the edge of the hole. **g**, Modelled image for a beam incident near the edge of a hole. **h**, Traversal of a 3.5 µm diameter hole with a 1 µm diameter beam. Blue circles are the beam position for representative data points at the center and 140 nm from the edge of the hole. **i**, Charging time evolution as function of position. Plotted Ronchigram spacing *k* includes 8.1 µm^−1^ from convergence of the beam applied to the sample. Solid line shows model for final lensing at a breakdown field of 4 MV*/*cm.

**Extended Data Fig. 3.**
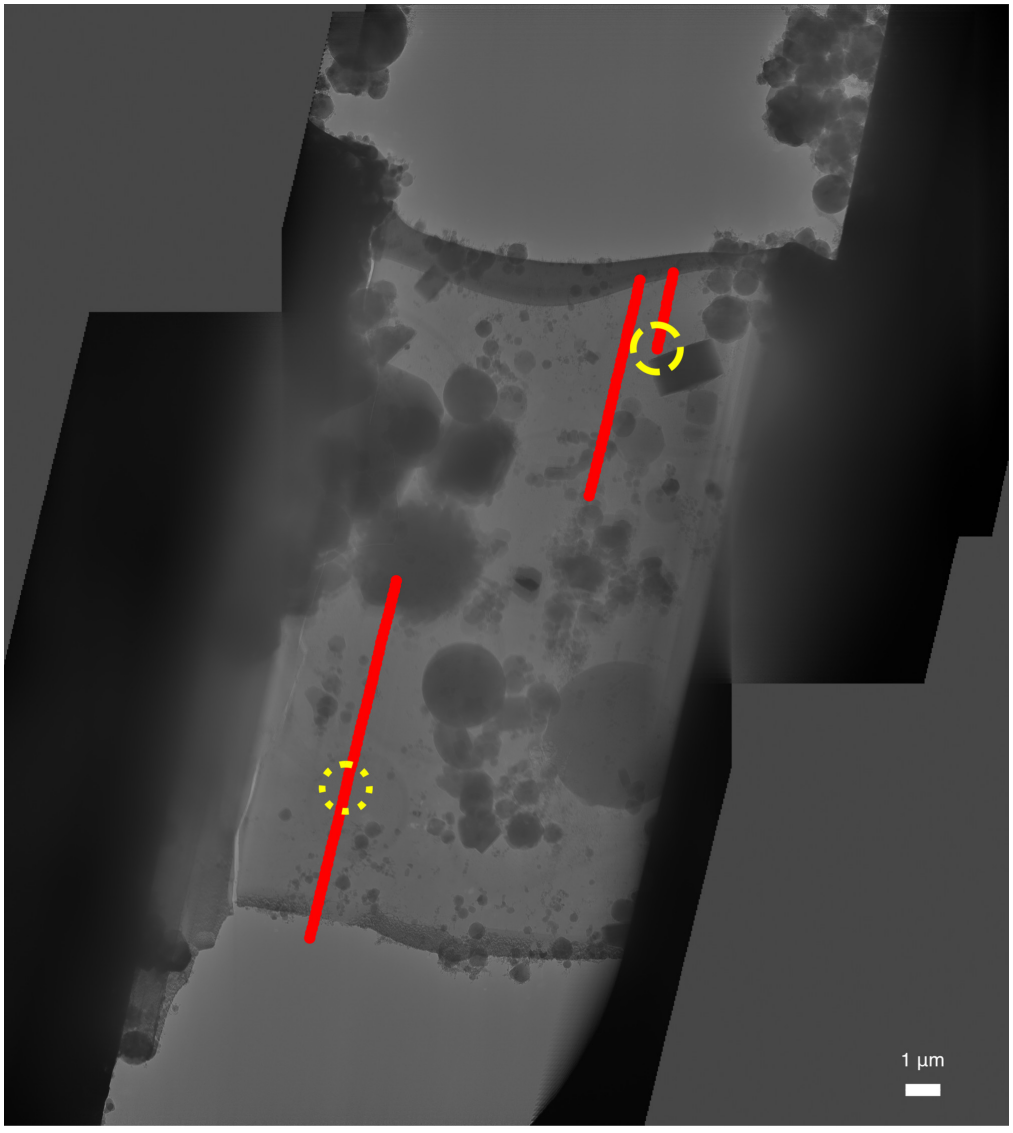
Montage image of the lamella used for data collection in Figure 2. Locations of images taken for distance to edge datasets are marked in red. Circles indicate beam size for representative images using in Fig. 2e (dashed circle) and Fig. 2f (dotted circle).

**Extended Data Fig. 4.**
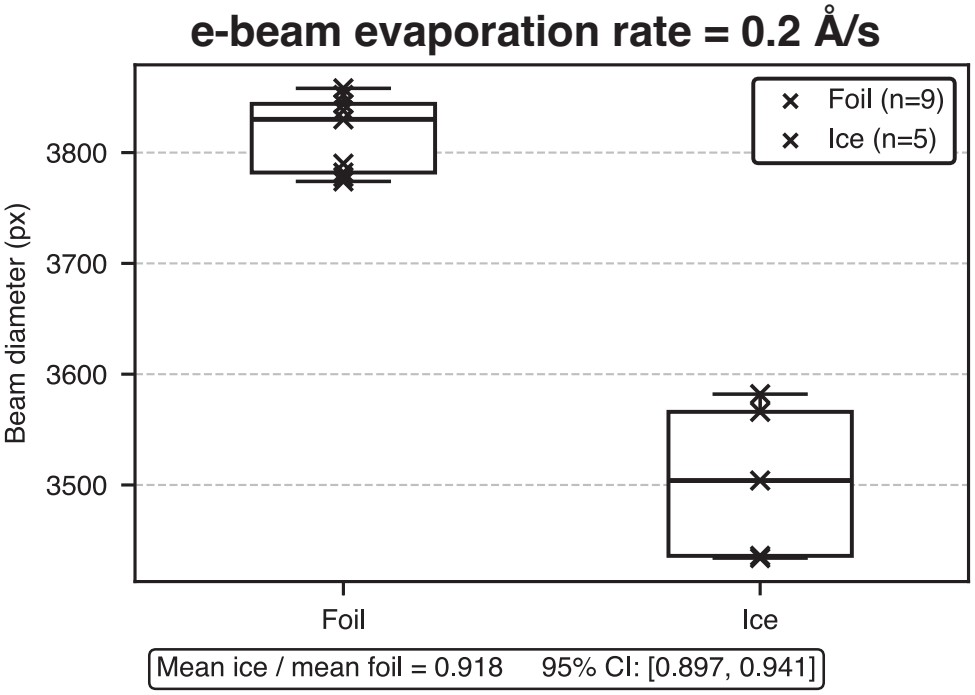
The deposition rate of evaporated carbon affects conductivity. Box plot of the beam size, measured in underfocused diffraction mode, for a beam irradiating ice vs irradiating the foil, for a grid with a 6 nm thick carbon film deposited at a rate of 0.2 Å/s. The film was not conductive, in spite of it being the same thickness as conductive films deposited at a rate of 1–4 Å/s. Boxes show the median and interquartile range (IQR), whiskers extend to the furthest point within 1.5× the IQR, and points are individual movies.

**Extended Data Fig. 5.**
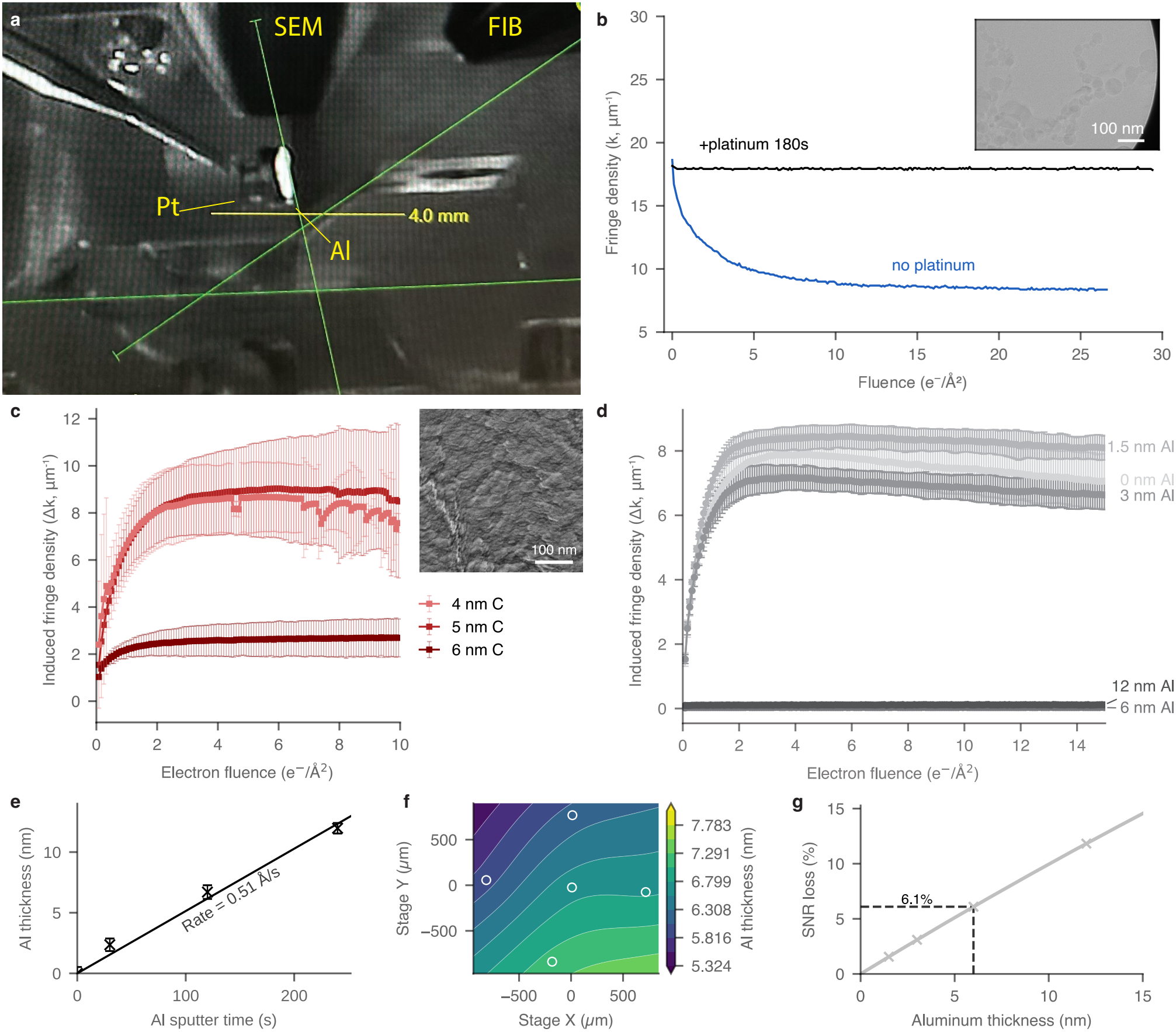
FIB-sputtering can reduce charging during TEM imaging. **a**, A 3 mm diameter aluminium pellet glued to the end of a platinum aperture and positioned close to the sample. The same position was used for carbon coating, but with a 3 mm carbon stub glued to a platinum aperture. Platinum sputtering had no extra material glued to the aperture. **b**, Plot showing the change in number of laser fringes per micron as a function of fluence for an uncoated specimen of BSA (blue) and a specimen sputtered with platinum using 12 kV, 150 nA argon for 180 s. The focus of the electron beam over vacuum was positioned below the laser plane, meaning the fringe spacing reduced as the sample accumulated positive charge. Each curve is one representative movie, of 13 recorded with platinum and 11 without. The inset shows a micrograph of the Pt film, which was non-uniform and high contrast. **c**, Plot of the fringe density vs fluence for carbon sputtered in the Hydra. Samples were sputter coated with carbon for 1 hour using a defocused 30 kV xenon beam at a current of 2.5 µA. The back focal plane was aligned above the laser plane, meaning that the fringe spacing increased as the samples charged. The inset shows a micrograph of the carbon film, which was non-uniform. **d**, Scatter plot of the induced fringe density due to charge accumulation vs fluence for different thicknesses of aluminium. Aluminium was sputtered for variable times using a defocused 30 kV xenon beam at a current of 2.5 µA. 6 nm was the thinnest coating that substantially reduced charge accumulation. **e**, Plot showing the fit of aluminum thickness, measured using energy filtered scattering loss in the TEM, vs sputtering time. Points are means of three measurements at each sputtering time. This gave a rate of 0.51 Å/s. **f**, A colormap of aluminium thickness across a grid demonstrates the thicknesses were within the range (5.3–7.8 nm). Thickness was measured three times at each of the five positions marked with white circles. **g**, Theoretical loss of SNR vs aluminium thickness, showing the 6 nm of aluminium causes around 6% SNR loss. All error bars are 95% confidence intervals.

**Extended Data Fig. 6.**
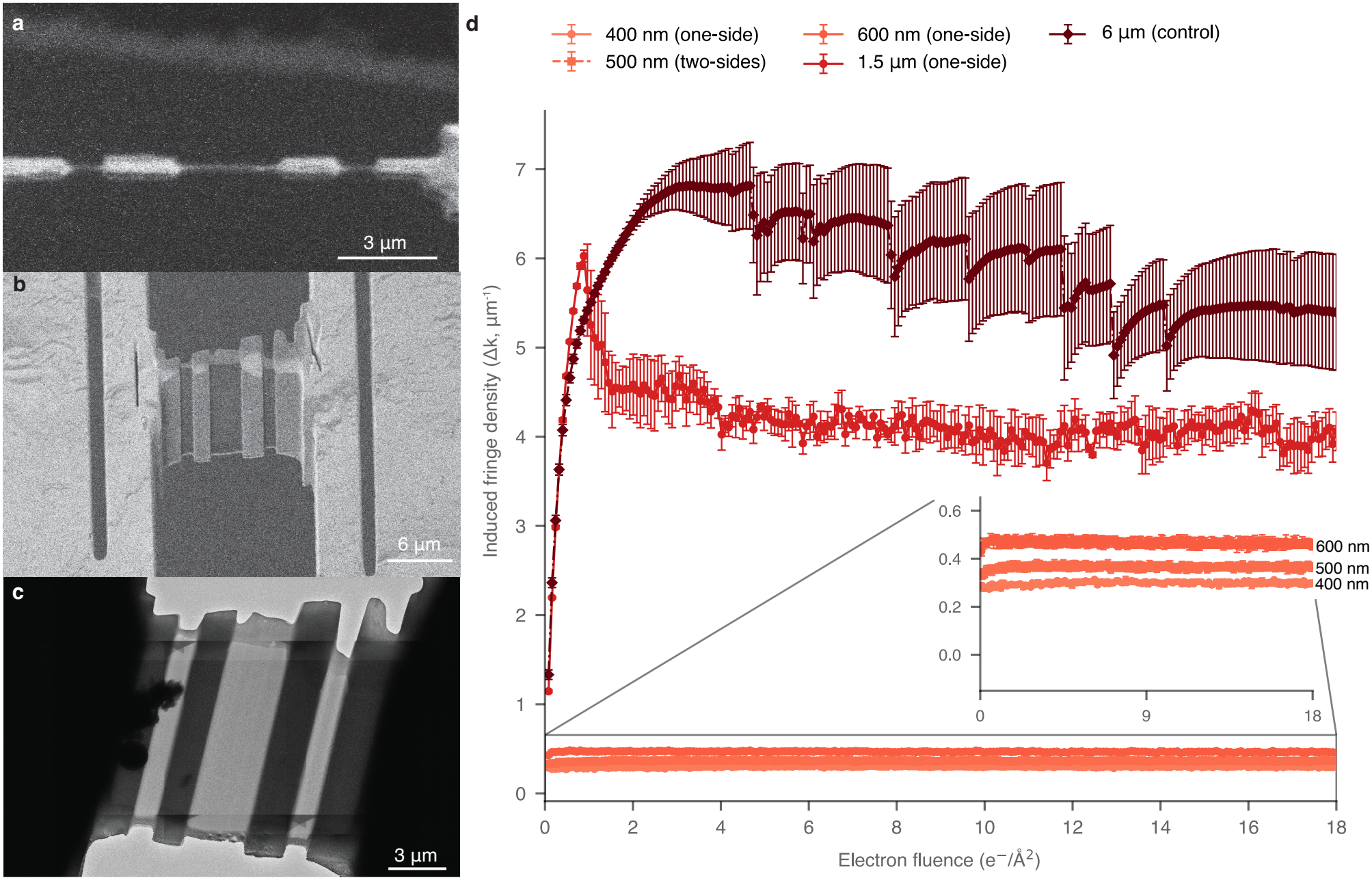
Furrow milling can be used to reduce charging. Lamellae can be prepared using the furrow milling method outlined in the Methods section. An example lamella is shown, imaged by the ion beam (**a**), the SEM (**b**), and the TEM (**c**). **d**, A scatter plot of fringe density, relative to vacuum, vs electron fluence for different distances of a beam of radius 900 nm to a ridge. “Two-sides” data were collected in the centre of the 1 µm furrows, and “one-side” data near the edges of the 3 µm furrow. Charge accumulation is substantially reduced when the beam is irradiating a ridge along with a furrow. Error bars are 95% confidence intervals.

**Extended Data Fig. 7.**
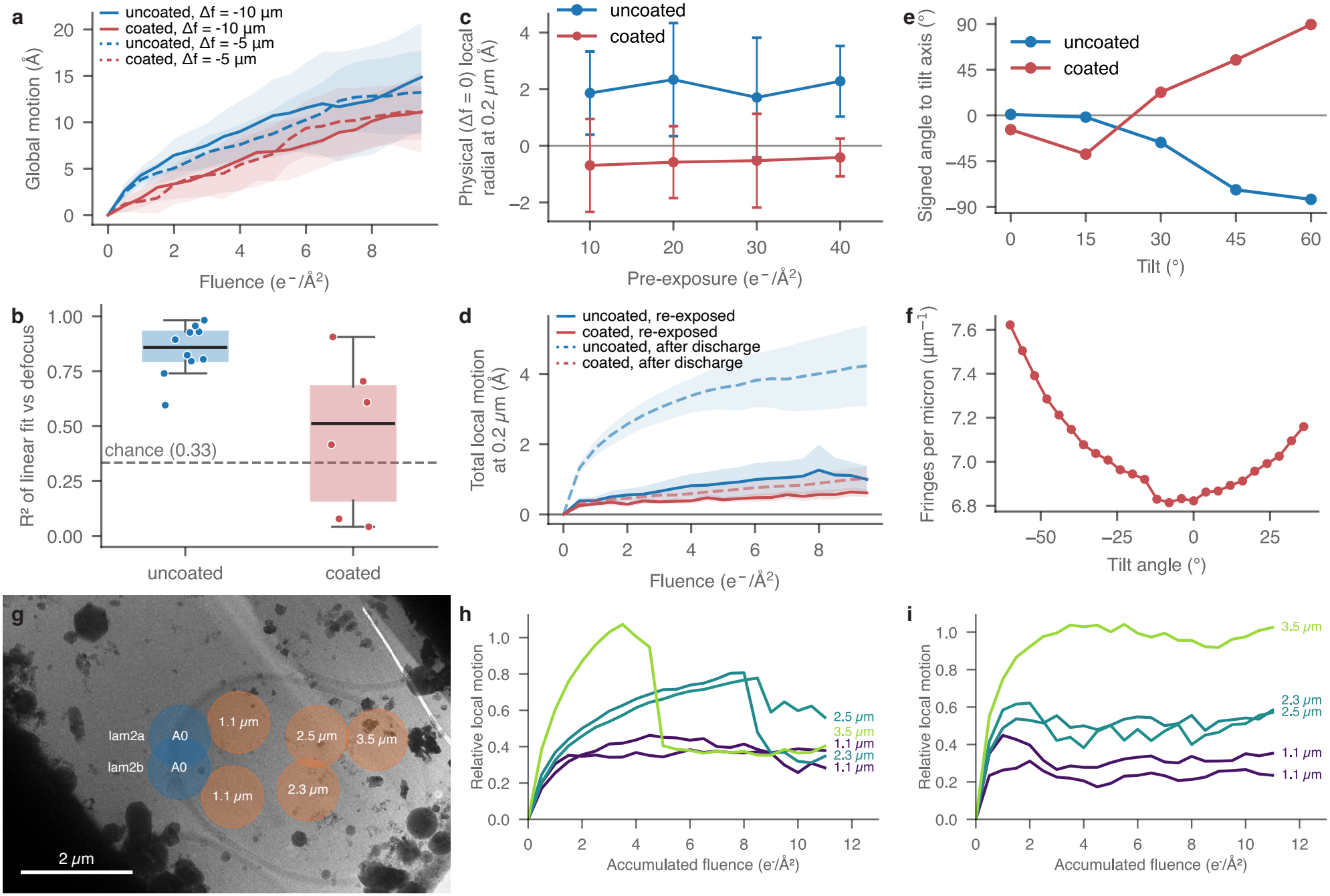
Carbon-coated lamellae move less than uncoated lamellae during data collection. **a**, Plot of the global motion as a function of fluence for uncoated and coated grids at −5 and −10 microns of underfocus. The global motion is greater in the uncoated specimen at the start of the exposure. **b**, Box plot of r^2^ from a linear fit of global motion vs defocus. The dependence of global motion on defocus suggests charging is increasing global motion. Boxes show the median and interquartile range (IQR), whiskers extend to the furthest point within 1.5× the IQR, and points are individual positions. **c**, Plot of the physical component of the local radial motion at 0.2 µm from the image centre, the part that does not reverse through focus, vs the fluence the site had received before the exposure. Blue, uncoated; red, carbon-coated. **d**, Plot of the local radial motion at 0.2 µm from the image centre vs fluence. The dashed lines are the motion after the lamella is discharged, the solid lines after an exposure without discharging. **e**, Angle to the tilt axis for the charge-induced physical local motion as a function of specimen tilt. The specimens move more perpendicular to the tilt axis as tilt angle increases, but coated and uncoated samples move in opposite directions. **f**, Plot of fringe density vs tilt angle for crossed laser phase plate on a carbon coated lamella. The strength of a charged lens increases as the tilt of the specimen increases. **g**, Low magnification micrograph of the lamella used for the data in plots **h** and **i**. Data are from two series on this uncoated lamella, each with a main site near the centre and other sites 1, 2 and 3 beam diameters from it. **h**, The local motion in each of the other sites after imaging the main site, relative to collecting on that site after a discharge, vs accumulated fluence. Motion was smallest at the sites closest to the main site, showing that imaging one position also charges the lamella around it. **i**, Plot as in (**h**), but for the main site after collecting an image at a certain distance away from it, relative to directly after discharging. Motion at the main site partly recovered towards its level after a discharge, more so when the other image was further away. All error bars are 95% confidence intervals.

**Extended Data Fig. 8.**
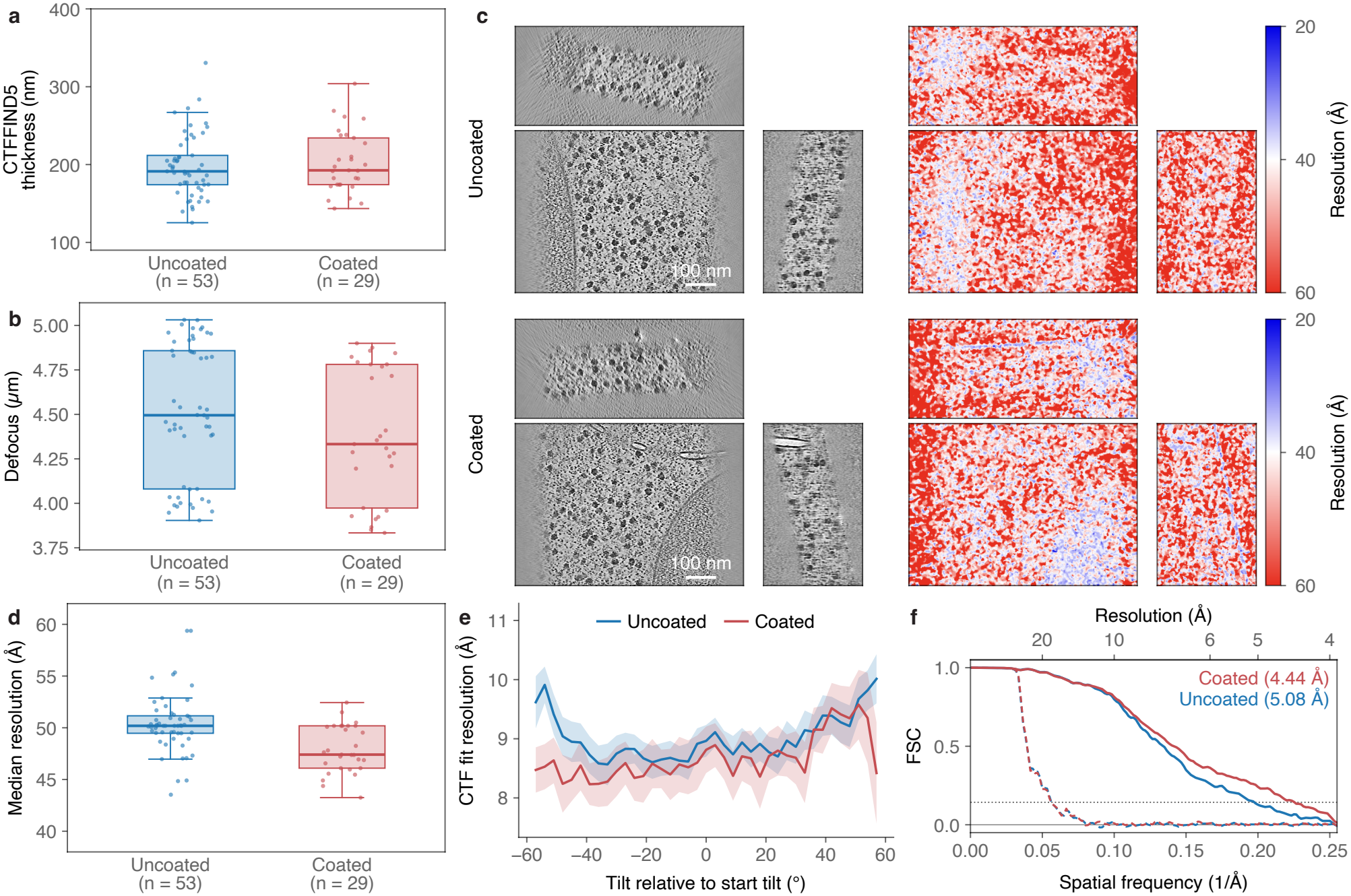
Carbon-coated lamellae give higher-resolution tomograms and subtomogram averages at matched thickness. **a**, Lamella thickness for each tilt series estimated with *CTFFIND5*, from the three tilts closest to the lamella flat angle. Thickness did not differ between conditions median 193 nm coated, 191 nm uncoated, *U* = 992.5, *r* = −0.07, *P* = 0.63. **b**, Defocus (underfocus) of each tilt series from the *Warp* tilt-series CTF fit, as the median over tilts. The target defocus was cycled between −4 and −5 µm (median 4.33 µm coated, 4.50 µm uncoated, *U* = 545, *r* = 0.29, *P* = 0.03). **c**, Example tomograms of an uncoated (top) and a carbon-coated (bottom) lamella, chosen from each condition and of similar thickness (175 and 182 nm by *CTFFIND5*). Left, central orthoslices of the tomogram (*XY*, with *XZ* above and *YZ* to the right), reconstructed at 6.5 Å/pixel, denoised and missing-wedge corrected with *IsoNet2*, and averaged over 10 nm about the central plane. Right, the same planes of the local-resolution map estimated with *RESOLVE* from odd and even half tomograms. **d**, Median local resolution within the lamella for each tomogram. Tomograms of coated lamellae have higher local resolution (median 47.4 Å versus 50.2 Å uncoated, *U* = 383, *r* = 0.50, *P* = 1.8 × 10^−4^). **e**, CTF fit resolution of individual tilt images estimated by *Warp*, as a function of tilt relative to the starting tilt. Lines show means and shaded regions 95% confidence intervals across tilt series. **f**, Fourier shell correlation between half maps of ribosome subtomogram averages from 8,000 randomly selected particles per condition, each subset refined independently in *M*. Solid lines show the masked FSC and dashed lines the FSC of phase-randomized masked half maps. The dotted line marks FSC = 0.143. At matched particle number, the coated map reaches 4.44 Å compared with 5.08 Å uncoated. *P* values are from two-sided Mann–Whitney *U* tests between tilt series (Methods). Boxes show the median and interquartile range (IQR), whiskers extend to the furthest point within 1.5× the IQR, and points are individual tomograms.

**Extended Data Fig. 9.**
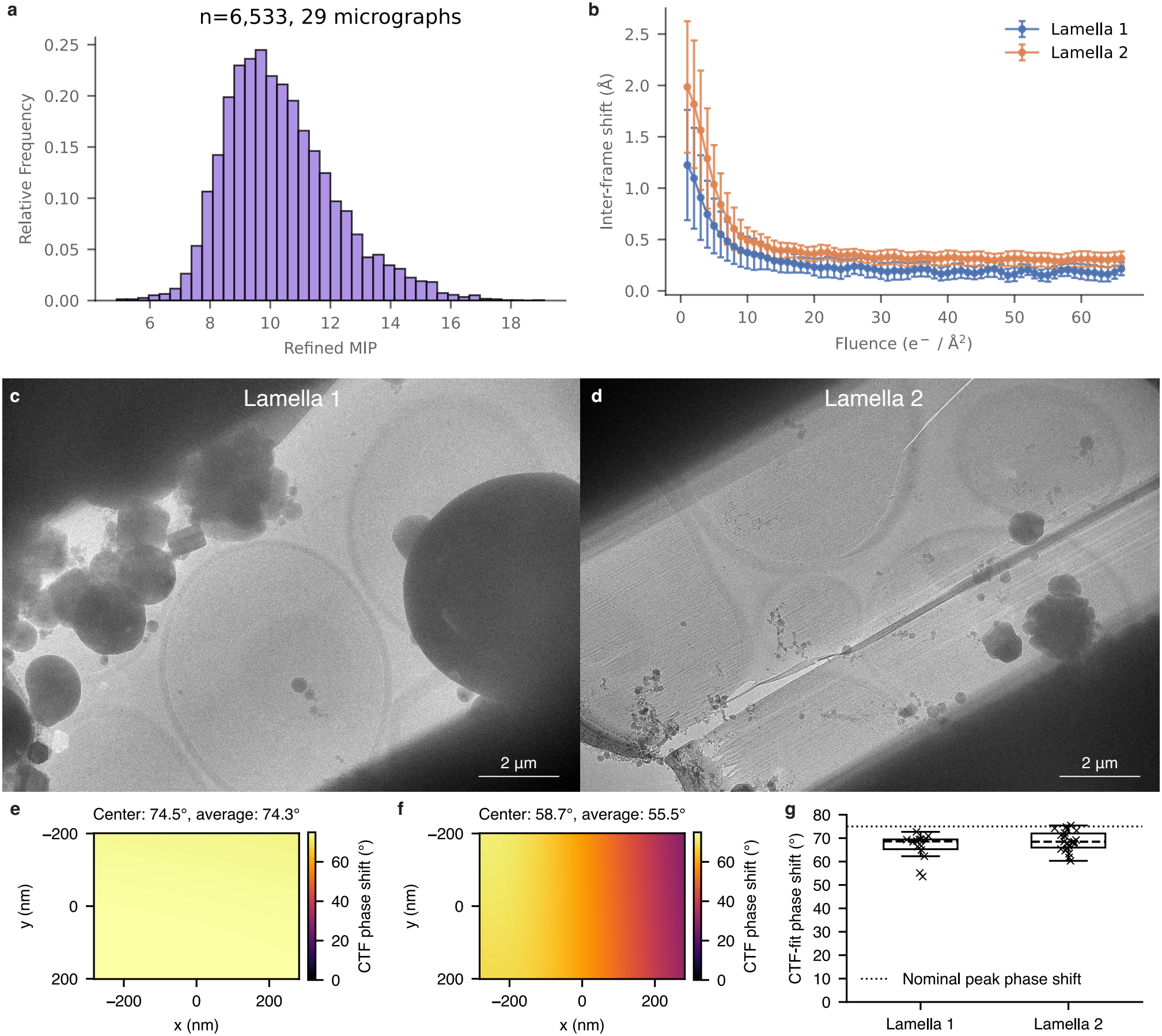
Evaluation of template matching results from LPP imaged lamellae. **a**, Histogram of refined maximum intensity projection (MIP) scores for the 6,533 LSUs detected in the 29 micrographs used for the SSU search. **b**, Scatter plot of the global motion of the 29 micrographs in **a**, 10 from the first lamella and 19 from the second. The refined MIP scores are similar to what would be expected from yeast LSUs, despite the higher than expected motion in the first 10 e^−^/Å^2^. **c**,**d**, Low magnification electron micrographs of the two lamellae that LPP data were collected on. **e**,**f**, Simulated phase shift for two micrographs, calculated by the fringe spacing and phase in the post-exposure Ronchigram. **e** is an example where we were on plane and aligned to an antinode and **f** an example of where we were both off-plane and not centred on an antinode. **g**, The mean phase shift in each micrograph, estimated by using a phase shift search in 2DTM. The dashed line is the maximum phase shift.

**Extended Data Fig. 10.**
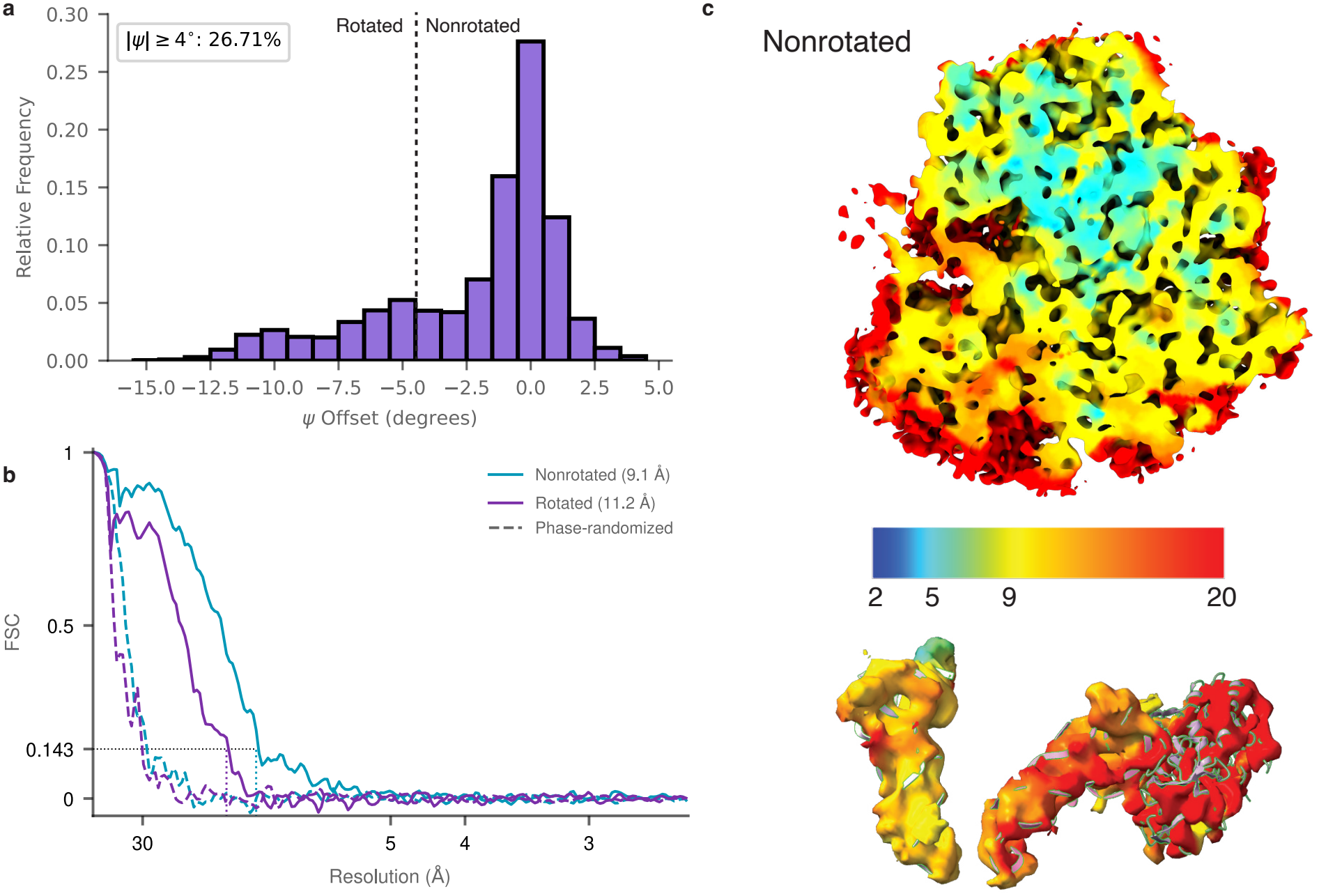
Both SSU rotation states can be reconstructed from LSU-derived orientations. **a**, Distribution of SSU rotation (*ψ* offset) from the constrained 2DTM search. Ribosomes with |*ψ*| *≥* 4° were classified as rotated and those with |*ψ*| < 4° as nonrotated. **b**, Fourier shell correlation (FSC) between half maps for the nonrotated (cyan) and rotated (purple) classes, each calculated with a mask around the SSU body in that class. Solid lines, FSC corrected for masking effects using phase-randomized half maps; dashed lines, FSC of phase-randomized half maps. **c**, Local resolution of the nonrotated reconstruction, estimated with RESOLVE, shown for the full ribosome and for the tRNAs in the A/T and P/P sites.

### Supplementary Information

**Supplementary Fig. 1.**
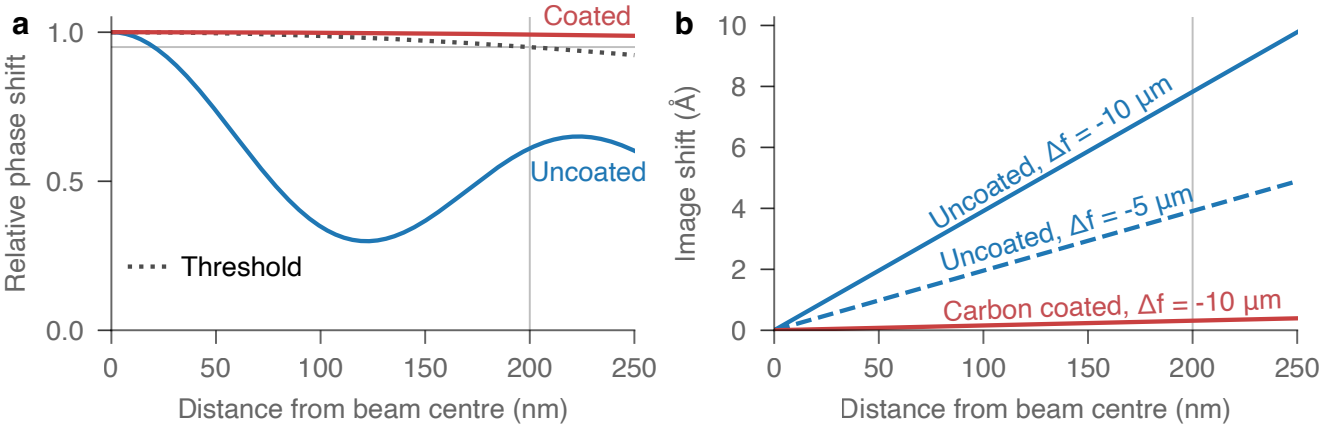
Predicted effect of charge-induced lensing on the LPP phase shift and on image motion. **a**, Azimuthally averaged phase shift, as a fraction of its maximum, against distance from the beam centre for residual fringe densities of 5 µm^−1^, typical of an uncoated lamella, 0.2 µm^−1^, typical of a carbon-coated lamella, and 0.51 µm^−1^, the threshold for stable LPP imaging in Fig. 3e (dotted). The vertical line marks 200 nm, the edge of a 400 nm field of view, and the horizontal line 95% of the maximum phase shift. **b**, Radial image shift from charge-induced lensing against distance from the beam centre at −10 and −5 µm defocus, for focal lengths of 2.6 mm (uncoated) and 64 mm (coated), calculated from the fringe densities in **a** with Eq. (1). Both panels are calculated from the models described in Methods.

## Supplementary Note 1 | Buckling of lamellae and single-particle specimens under irradiation

### Purpose

In lamellae, uncoated specimens moved outwards on irradiation, whereas carbon-coated specimens moved much less and slightly inwards (Fig. 4c,d). Here we show that expansion of the ice, whatever its cause, can appear as inward motion when carbon is on the convex face. We illustrate this with apoferritin on UltrAuFoil grids, where the ice is known to buckle away from the grid bars on freezing. ^1^

### Experimental design

We compared apoferritin grids with no carbon against grids with 6 nm of carbon evaporated onto the foil side, which is the convex face of the buckled ice. The beam was 2.4 µm in diameter, larger than the 2 µm holes, and images were collected at a defocus of −5 µm. Movies were recorded to a total fluence of 17.5 e^−^/Å^2^ in 40 frames, with 18 movies from coated grids and 5 from uncoated grids. Full conditions are given in the Methods.

### Result

The local radial motion increased steadily through the exposure to approximately 14 Å without carbon and reached approximately 4 Å inwards with carbon by the end of the exposure (Supplementary Fig. 2a). The particles moved outwards, away from the image centre, on the specimen without carbon, whereas with carbon on the foil side they moved inwards (Supplementary Fig. 2b,c). This is consistent with expansion of the ice in a buckled specimen. Without carbon, the expansion moves particles outwards in projection. A carbon film does not expand, so a film on the convex face restrains the expansion and the ice flattens, which moves particles inwards (Supplementary Fig. 2d–f). Expansion of the ice can therefore appear as inward motion when carbon is on the convex face.

### Possible origin of lamella curvature

On lamellae, the physical component of charge-induced motion was directed away from the grid (Fig. 4e), as if lamellae were already bowed away from the grid and buckled further as they expanded under irradiation. We speculate that the compressive stress arises during freezing, when water expands as it vitrifies while the metal grid contracts. This stress is likely applied asymmetrically, because cells taper away from the grid, leaving more ice close to it, and the grid compresses the specimen from below. Thinning the specimen into a lamella reduces its resistance to bending, so this load, concentrated on the grid side, bows the lamella away from the grid. A carbon film on the convex face, which does not expand under the beam, would then flatten the lamella, as for the single-particle specimens described above.

**Supplementary Fig. 2.**
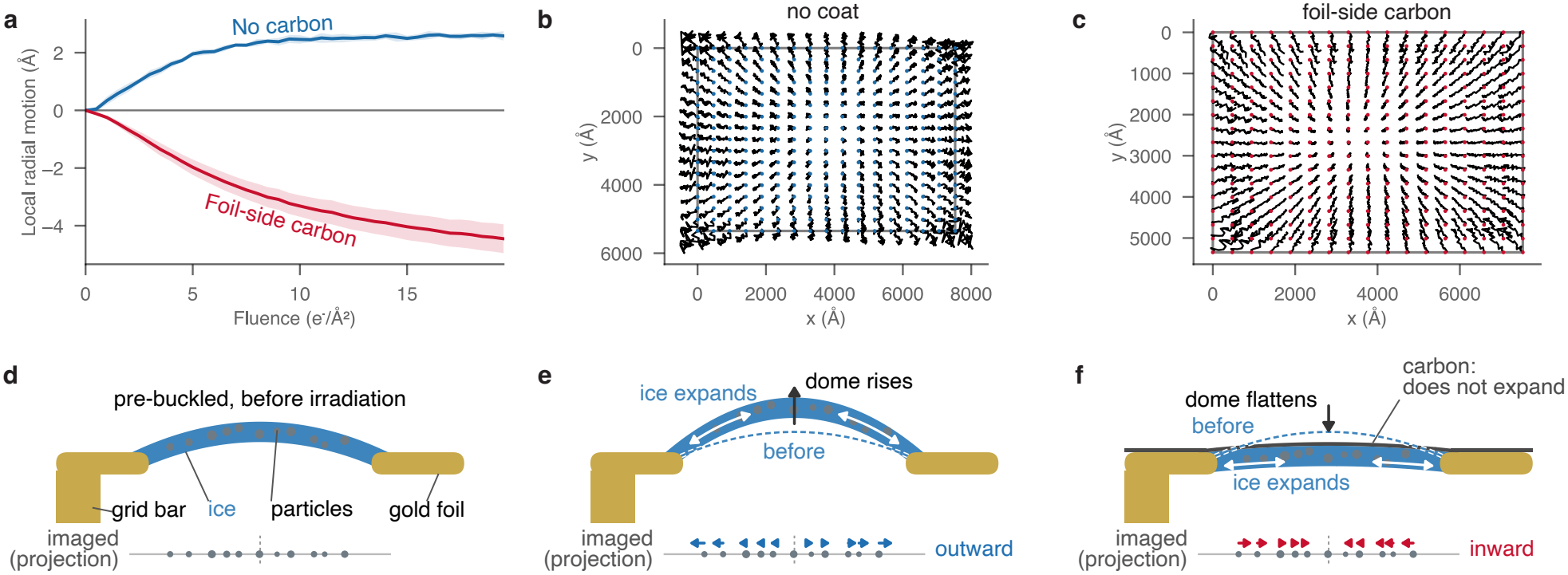
Carbon coating on the foil side reverses beam-induced motion of single-particle specimens. (**a**), Mean local radial motion as a function of fluence, with positive being away from the centre of the image and negative towards the centre. Lines are the means of 5 (no carbon) and 18 (foil-side carbon) movies, and shaded regions are 95% confidence intervals. (**b**,**c**), Local motion trajectories for apoferritin on UltrAuFoil R2/2 grids without carbon (**b**) and with 6 nm of carbon on the foil side (**c**), with 60× scaling. (**d–f**), Proposed mechanism, described in Supplementary Note 1. Before irradiation, the ice is buckled away from the grid bars (**d**). Without carbon, expansion of the ice raises the dome and particles move outwards in projection (**e**). With carbon on the convex face, which does not expand, the dome flattens and particles move inwards (**f**).

**Supplementary Fig. 3.**
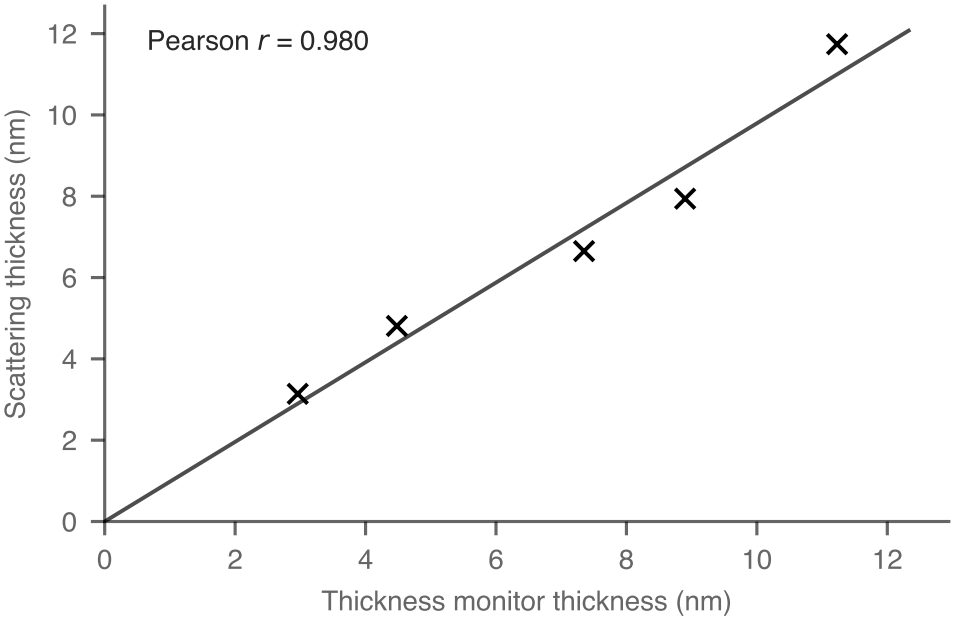
Crystal thickness monitor calibration of evaporated carbon. Scatter plot comparing the carbon thickness from a crystal thickness monitor in the electron beam evaporator (x-axis) and the thickness measured in the TEM (y-axis). The TEM measurement compared the electron counts with and without an energy filter using an inelastic mean free path of 186 nm. The gradient of the fit is 0.979.

## Supplementary Movie

**A. Supplementary Movie A**

Movie of a Ronchigram on an uncoated yeast lamella, showing the change in fringe spacing as the specimen accumulates positive charge throughout the exposure. The beam diameter is 1 µm.

**B. Supplementary Movie B**

Movie of a Ronchigram on a yeast lamella coated with 6 nm of carbon. The fringe spacing is stable throughout the exposure. The beam diameter is 1 µm.

